# Regulation of RhoA Dynamics at the Lamellipodia by ARHGAP29/Rap2 Complex During Cell Migration

**DOI:** 10.64898/2026.12.19.775482

**Authors:** Andrew Neumann, Revathi Sampath, Daniella Menjivar, Rytis Prekeris

**Affiliations:** Department of Cell and Developmental Biology, School of Medicine, University of Colorado Anschutz Medical Campus, Aurora, CO 80045, USA; Institute of Cardiology, Lithuanian University of Health Sciences, Kaunas LT-50162, Lithuania

## Abstract

Cell migration is a vital process involving the tight coordination of the actin cytoskeleton to form distinct leading and lagging edges, with branched actin classically defining the leading edge and contractile ventral stress fibers defining the lagging edge. Rho GTPases are largely considered the major regulators of these actin structures. Here, we define the role and regulation of ARHGAP29, a leading edge localized RhoA GAP implicated in cancer metastasis and non-syndromic cleft palate. We show that ARHGAP29 inactivates RhoA at lamellipodia ruffles, allowing for formation and maturation of contractile, leading edge localized transverse arcs. Additionally, we show that ARHGAP29 function is regulated by the Rap2 GTPase. Rap2 binds dimeric ARHGAP29, promoting its oligomerization. Finally, in this interaction, ARHGAP29 is also able to serve as a Rap2 GAP. As such, we demonstrate how ARHGAP29 is regulated, allowing it to function in establishing polarity during cell migration.

## INTRODUCTION

Cell migration is a complex and tightly regulated process which plays a vital role in organism function, including development and immune response (Franz et al., 2002; Trepat et al., 2012). Consequently, dysregulation of migratory processes can result in a variety of disorders such as congenital developmental defects and cancer cell metastasis (Bravo-Cordero et al., 2012). While many factors contribute to proper migration, the actin cytoskeleton is one of key elements providing the forces needed for directional cell movement. During mesenchymal cell migration, the actin cytoskeleton polarizes to from distinct leading (also known as lamellipodia) and lagging (also known as uropod) edges. At the leading edge, branched actin polymerization is driven by the Arp2/3 complex, thus creating a force that pushes the leading edge of the cell forward (Mullins et al., 1998; Bisi et al., 2013; Li et al., 2022). Additionally, this branched actin structures creates a lamellipodia, a ruffling leading edge structure, which allows for both migration directionality and the ability for the cell to push its way through extracellular matrix (Mullins et al., 1998; Suraneni et al., 2012; Gorelik and Gautreau, 2015; Molinie and Gautreau, 2017; Simanov et al., 2021; Li et al., 2022). Conversely, at the lagging edge of the cell, actin is polymerized to form actomyosin ventral stress fibers. These stress fibers are composed of linear actin filaments cross linked by non-muscle myosin II motors (nmMyoII). Activation of nmMyoII causes contraction of linear actin filaments. Contractile forces are converted to traction forces by focal adhesions (FAs) that are connected to the extracellular matrix, thus resulting in lagging edge contraction (Cramer et al., 1997; Hotulainen and Lappalainen, 2006; Kolega, 2006; Naumanen et al., 2008; Richter et al., 2021). These distinct leading and lagging edge structures must be tightly regulated to allow for proper cell polarization and locomotion during migration.

It is now well stablished that during cell migration, the actin cytoskeleton is regulated by small monomeric GTPases. GTPases act as molecular switches, being activated and inactivated based on their GTP-binding state. GTPases are active when bound to GTP and can be inactivated by GTPase Activating Proteins (GAPs) which promote GTPase hydrolysis of GTP, converting the GTPase to be in its inactive GDP-bound state. GTPases can be re-activated by Guanine Nucleotide Exchange Factors (GEFs) which replace GDP with GTP, rendering a small monomeric GTPases to its GTP-bound state (Bourne et al., 1990; Bos et al., 2007; Segev, 2011; Neumann and Prekeris, 2023). While a multitude of GTPases play crucial roles in the cell, the Rho family of GTPases play a major role in regulating the actin cytoskeleton dynamics during cell migration. Rac1 GTPase is localized to and active at the leading edge of the cell where its activity promotes Arp2/3 complex activation and branched actin polymerization (Kraynov et al., 2000; Kurokawa et al., 2003; Wang et al., 2010). In contrast, RhoA is largely considered to be localized to and active at the lagging edge of the cell where it promotes linear actomyosin contractility (Ridley and Hall, 1992; Chrzanowska-Wodnicka and Burridge, 1996; Watanabe et al., 1999; Julian and Olson, 2014).

Spatial separation and mutually exclusive activation of RhoA and Rac1 GTPases has widely been considered the driver of front-to-back polarity and proper regulation of actin polymerization during cell migration. However, it was recognized that active RhoA is also present at the leading edge of the cell where it is necessary for proper lamellipodia ruffling (O’Connor et al., 2000; Kurokawa and Matsuda, 2005; Heasman and Ridley, 2010; O’Connor and Chen, 2013). The finding that RhoA can be activated at the leading edge presents a conundrum as RhoA and Rac1 activity is usually mutually antagonistic. Consequently, leading edge RhoA activity should result in inhibition of Rac1-dependent Arp2/3 activation and branched actin formation (Zenke et al., 2004; Bustos et al., 2008; Sanz-Moreno et al., 2008; Saito et al., 2012; Schaks et al., 2019; Wong et al., 2023). Thus, highly dynamic and cyclical activation of RhoA or Rac1 is needed to maintain the constant cycling of lamellipodia contraction and extension that is key to cell migration. The molecular machinery governing this RhoA activation/inhibition cycles at the leading edge remains to be fully understood and is the focus of this study.

We previously demonstrated that another small monomeric GTPase, Rap2, plays an important role in cell migration and establishment of front-to-rear polarity. We have shown that Rap2 interacts (directly or indirectly) with ARHGAP29 which is enriched in ruffles of the lamellipodia (Neumann et al., 2025). ARHGAP29 is a known RhoA GAP which has been largely studied in the context of regulation of endothelial barriers where it deactivates RhoA to modulate the strength of cell-cell adhesions (Saras et al., 1997; Xu et al., 2011; Post et al., 2013; Post et al., 2015; Barry et al., 2016; Müller et al., 2020). Additionally, it has been shown that mutations in ARHGAP29 can cause non-syndromic cleft palate (Leslie et al., 2012; Liu et al., 2017; Paul et al., 2017; Adelizzi et al., 2026) and that ARHGAP29 is upregulated in a variety of metastatic cancer types (Ripperger et al., 2007; Meng et al., 2018; Kolb et al., 2020; Shimizu et al., 2020; Jiang et al., 2023b). However, how ARHGAP29 is regulated during cell migration and where it inactivates RhoA is still unclear. Investigating these aspects of ARHGAP29 function is the goal of this study and will further understanding into migration defects during cleft palate and cancer cell metastasis.

In this study we use migratory triple negative breast cancer cells (MDA-MB-231) to demonstrate the role of ARHGAP29 as a RhoA GAP and to show that it regulates stress fiber contractility and leading edge dynamics during cell migration. We also map RhoA and Rap2 interaction domains within ARHGAP29 and demonstrated that while both of them bind to a GAP domain of AHGAP29, Rap2 interaction also requires ARHGAP29 dimerization via its F-Bar domain. Furthermore, we show that ARHGAP29 dimerization/oligomerization at the leading edge also appears to be stabilized/promoted by its binding to Rap2. Surprisingly, we also found that ARHGAP29 can function as a GAP for Rap2, although not as efficiently as for RhoA. Based on all these data we propose that ARHGAP29 formation of dimers/oligomers at the leading edge of the migrating cell is promoted by Rap2, and that this is required for ARHGAP29 function to inactivate RhoA. Finally, we also suggest that AGHGAP29 ability to GAP Rap2 may also be involved in mediating disassembly of ARHGAP29 dimer/oligomer at the leading edge, thus regulating the duration of ARHGAP29 function at the lamellipodia and, consequently, allowing for RhoA activation/inactivation cycle during lamellipodia ruffling.

## RESULTS

### ARHGAP29 is necessary for cell migration and establishment of front-to-back polarity

ARHGAP29 has been previously implicated in cancer cell migration and invasion (Ripperger et al., 2007; Meng et al., 2018; Kolb et al., 2020; Shimizu et al., 2020; Jiang et al., 2023b). However, how it functions during breast cancer cell migration remains to be fully understood. Accordingly, we created an ARHGAP29 knock-out (KO) MDA-MB-231 cell line (Fig. S1A). Two clones were made: ARHGAP29 KO2 which was homozygous across two alleles for a single nucleotide insertion, and ARHGAP29 KO1 which contained one allele with a single nucleotide insertion and one allele with a single nucleotide deletion (Fig. S1B). Consistent with the involvement of ARHGAP29 in regulating cell migration we found that ARHGAP29 KO cells migrate a shorter distance than control cells (Fig. 1A). Notably, this difference was not a result of lower migratory speed (Fig. 1B), but instead a result of a loss of directionality during migration (Fig. 1C). These data suggest that instead of being part of the core migratory machinery, ARHGAP29 may regulate directionality during cell migration.

**Figure 1:**
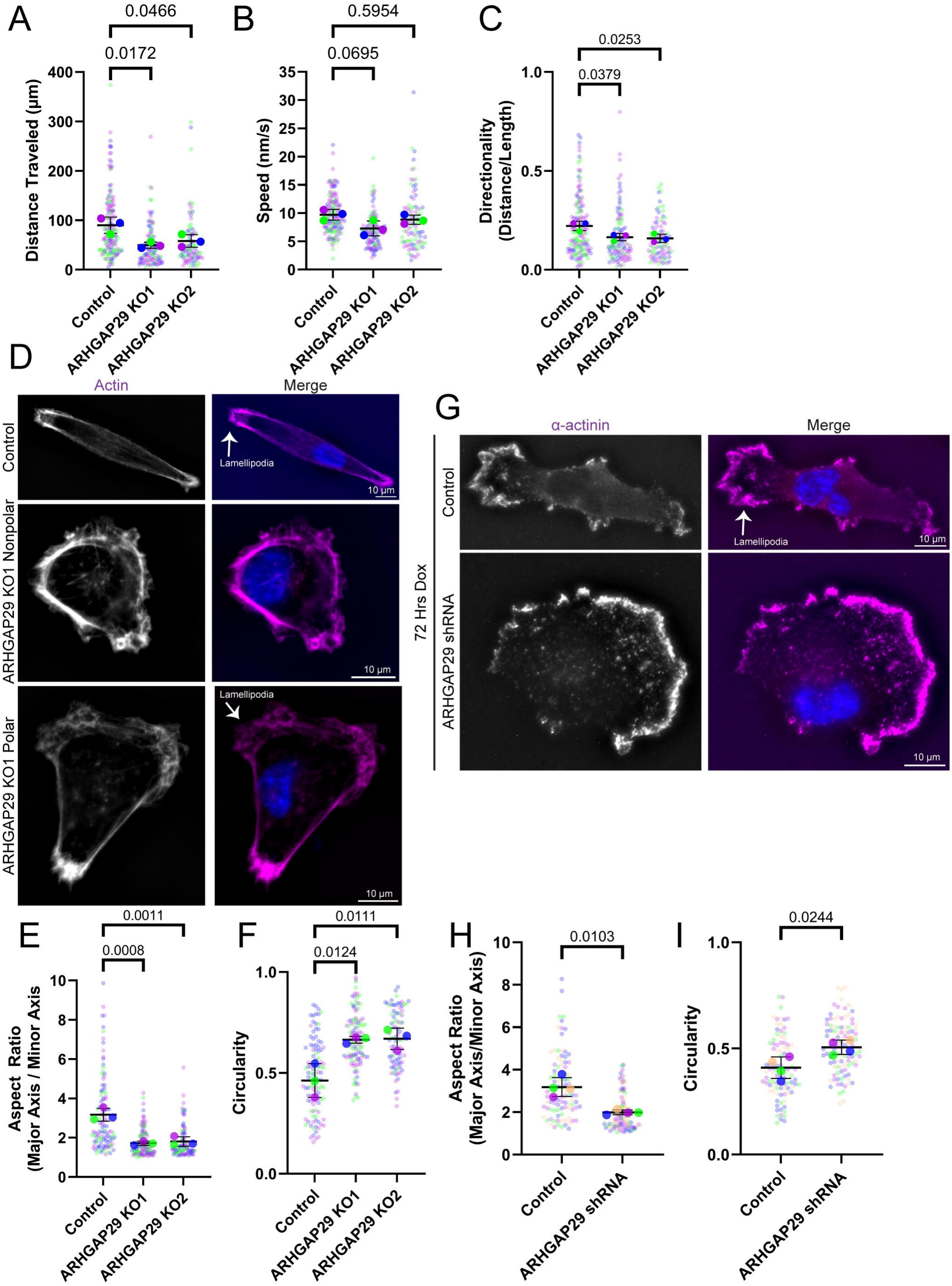
ARHGAP29 regulates cell migration and polarity. **(A-C)** Summarized data of control and ARHGAP29 KO MDA-MB-231 cells from time-lapse imaging of individual cell random migration assay. The total distance the cells migrated in a straight line from start to end **(A)** the velocity at which the cells migrated **(B)** and the directionality of the migrating cells (C). **(D-F)** Phalloidin staining of control and ARHGAP29 KO MDA-MB-231 cells. Quantifications showing the cell aspect ratio **(E)** and cell circularity (F). **(G-I)** anti-α-actinin staining of control and ARHGAP29 shRNA MDA-MB-231 cells treated with 72 hours of doxycycline. Quantifications showing the cell aspect ratio **(H)** and cell circularity **(I).**

Establishment and maintenance of front-to-back polarity is key to directional cell migration. Thus, to further investigate whether ARHGAP29 is needed for front-to-back polarity we used immunofluorescence microscopy (IF) to visualize the actin cytoskeleton polarization in migrating cells. While control MDA-MB-231 cells display distinct lagging and leading edges, hallmarked by a ruffling lamellipodia, ARHGAP29 KO cells were often observed to not have notable leading or lagging edges and displayed a circular morphology (Fig. 1D). Notably, even few ARHGAP29 KO cells which appeared to contain leading or lagging edges had wider lamellipodia as compared to control cells (Fig. 1D). To quantify polarization of migrating cells we measured cell aspect ratio (ratio between major and minor axes of the cell) and circularity (Wong et al., 2023; Neumann et al., 2025). We found that ARHGAP29 KO cells demonstrated a decrease in aspect ratio as well as an increase in circularity (Fig. 1E-F). This is consistent with our hypothesis that ARHGAP29 is necessary for establishment/maintenance of front-to-back polarity of MDA-MB-231 cells.

Surprisingly, while ARHGAP29 KO cells displayed a distinct lack of front-to-back polarity, overtime we observed that the defects in polarity phenotypes appeared to become less pronounced. This indicates that over time ARHGAP29 KO cells are likely capable of compensating for ARHGAP29 loss. To control for this apparent compensation, we created MDA-MB-231 cell lines stably expressing a doxycycline-inducible shRNA targeting the 3’UTR of ARHGAP29 (Fig. S1C). We will be using these cells for most of our remaining experiments in this study. First, we used an anti-α-actinin antibody (a non-contractile marker of linear actin cytoskeleton filaments) and observed a loss of distinct leading and lagging edges in our ARHGAP29 knockdown (KD) cells. This phenotype was similar to the one observed in ARHGAP29 KO cells (Fig. 1G). Similarly to ARHGAP29 KO cells, ARHGAP29 KD cells had decreased aspect ratio and increased circularity as compared to control cells (Fig. 1H-I). Additionally, live imaging confirmed that the wider lamellipodia in ARHGAP29 KD cells contained ruffling actin (Video 1-2). Thus, our KO and KD cells demonstrate that loss of ARHGAP29 results in front-to-back polarity defects, establishing ARHGAP29 as being necessary for directional cell migration.

### ARHGAP29 inhibits RhoA activity at the leading edge of migrating cells

The observed loss of front-to-back polarity in migrating cells upon ARHGAP29 loss suggests a possible defect in spatiotemporal control of Rho GTPase activity. While ARHGAP29 has been previously suggested to be a RhoA GAP (Saras et al., 1997; Xu et al., 2011; Müller et al., 2020), it remains to be fully determined whether it regulates RhoA during cell migration. Furthermore, the specificity of GAP activity of full-length ARHGAP29 has never been tested, and it is known that specificity toward particular small monomeric GTPases is often influenced by protein domains outside their predicted GAP domains (Wong et al., 2023; Soubias et al., 2025). To that end, we wanted to develop *in vitro* binding and GAP assays to systematically test whether ARHGAP29 is a GAP for RhoA in migrating cells and determine the roles of different ARHGAP29 domains in regulating localization and specificity of GAP activity. ARHGAP29 contains 3 distinct domains: an F-Bar domain, a C1 domain, and a RhoGAP domain (Fig. 2A). The role of these domains during cell migration remains to be determined. To begin testing the role of these domains we first purified recombinant ARHGAP29 C1-RhoGAP domain from *E. coli* for use in binding and GAP assays. We decided to combine C1 and GAP domains since recent *in silico* modeling suggested that C1 domain may be necessary for specificity of GAP domain interaction with its substrate (Kouchi and Kojima, 2025). Purified C1-RhoGAP domain was then used in glutathione bead pulldown assays using recombinant GST-RhoA locked with either GDP or a non-hydrolysable GTP analog (GMP-PNP, GTP S, or GMP-PCP, as noted in specific experiments). This pull-down assay demonstrated that recombinant C1-RhoGAP has a preference for GTP-bound GST-RhoA as compared to GDP-bound GST-RhoA (Fig. 2B-C). This preferential binding for a GTPase in its GTP bound form is what would be expected from a GAP. To more directly test whether recombinant C1-GAP can stimulate RhoA GTPase activity, we used a GAP assay that measures the release of free phosphate produced during a GTPase reaction. Combining the ARHGAP29 C1-RhoGAP domain with GST-RhoA resulted in an increase in free phosphate as compared to phosphate production from GST-RhoA alone (Fig. 2D-E, Fig. S2A-C). These data demonstrate that *in vitro* the recombinant C1-RhoGAP domain of ARHGAP29 is capable of functioning as a GAP for RhoA.

**Figure 2:**
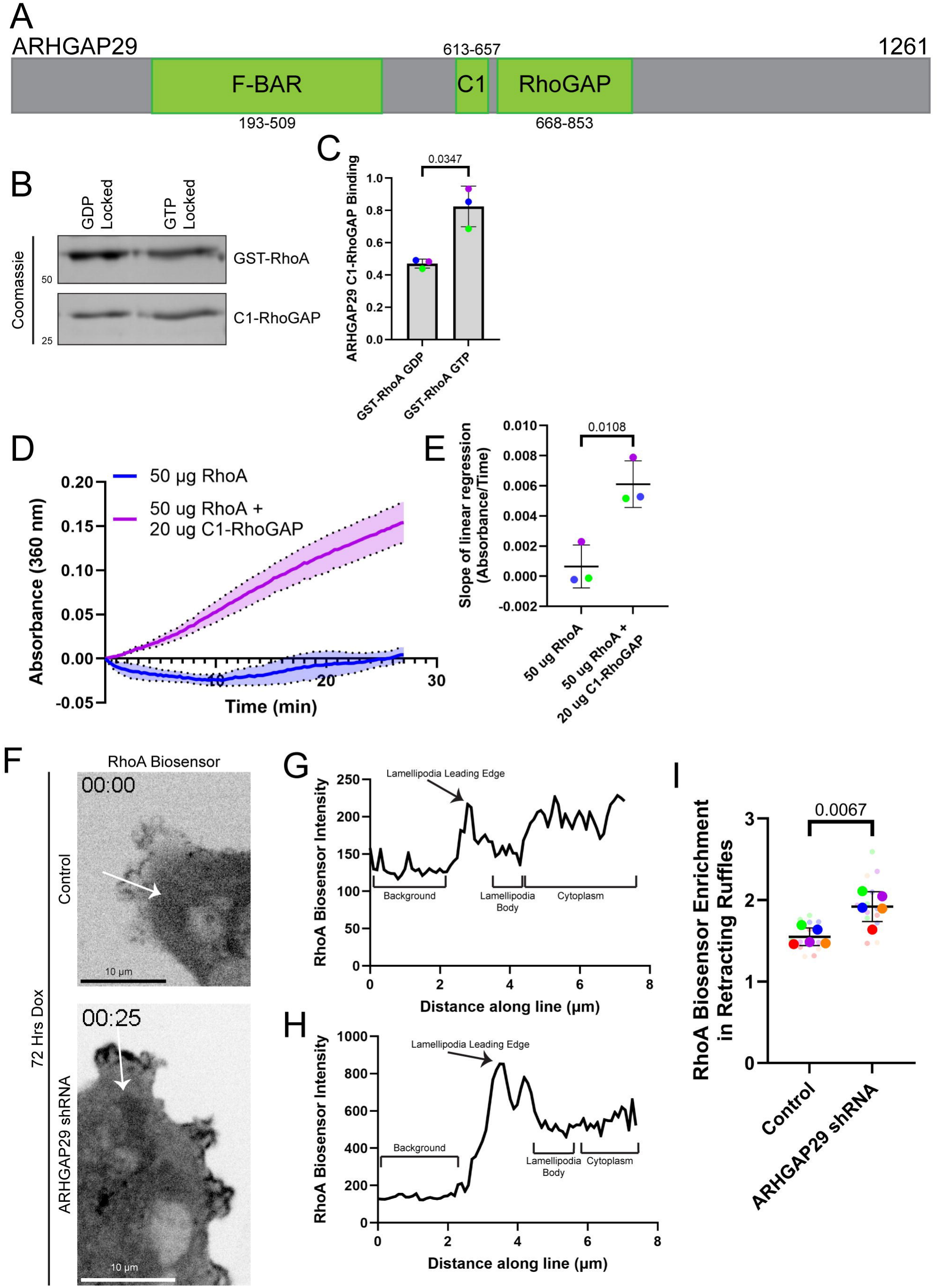
ARHGAP29 is a RhoA GAP at the lamellipodia. **(A)** Linear schematic showing the predicted location of the F-BAR, C1 and RhoGAP domains of ARHGAP29 in green. Grey represents areas predicted to be intrinsically disordered regions. **(B-C)** Coomassie stained gel showing pulldown of GDP and non-hydrolyzable GTP analog locked GST-RhoA binding the ARHGAP29 C1-RhoGAP domain. Quantified in panel **(C)** by normalizing ARHGAP29 C1-RhoGAP binding to the quantity of GST-RhoA per condition. **(D-E)** ARHGAP29 C1-RhoGAP domain GAP assay on RhoA. Assay measures increase in absorbance at 360nm upon free phosphate generation across 3 replicates. Error represents SEM. Quantification of speed of GTP hydrolysis reaction (slope of linear regression fit to each replicate) (E). **(F-I)** Analysis of control and ARHGAP29 shRNA cells treated with 72 hours of doxycycline and expressing dTom-2xrGBD (RhoA biosensor). **(F)** One frame images of timelapse videos. Line scan analysis from lines drawn in **(F)** of RhoA biosensor intensity at the lamellipodia from control **(G)** and ARHGAP29 shRNA **(H)** cells. Quantification of enrichment (peak/valley) of RhoA biosensor in lamellipodia ruffles **(I).**

While it has been reported that ARHGAP29 loss increases whole cell RhoA activity (Saras et al., 1997; Xu et al., 2011), it has not been shown where ARHGAP29 functions. Because we have previously reported that ARHGAP29 is localized to the lamellipodia of migrating cells (Neumann et al., 2025) and ARHGAP29 loss affects lamellipodia formation, we hypothesized that ARHGAP29 regulates RhoA activity at the leading edge of migrating cells. To test this hypothesis, we used live imaging of a biosensor measuring active RhoA at ruffling lamellipodia (Mahlandt et al., 2021). RhoA biosensor enrichment was observed at both control and ARHGAP29 KD ruffles (Fig. 2F), consistent with previous reports that RhoA activation is needed for lamellipodia ruffling (O’Connor et al., 2000; Kurokawa and Matsuda, 2005; O’Connor and Chen, 2013). To calculate biosensor enrichment at the lamellipodia ruffles, a line was drawn through the lamellipodia at 3 time points across each individual cell. Biosensor fluorescent intensity across the line was calculated. Fluorescent intensity was measured in two distinct regions: biosensor signal at the leading edge of lamellipodia (fluorescent peak) and biosensor signal at the lamellipodia body (fluorescent valley) (Fig. 2 G-H). As shown in figure 2I, ARHGAP29 KD led to an increase in RhoA biosensor signal at the lamellipodia ruffles, consistent with the predicted role of ARHGAP29 as a RhoA GAP at the lamellipodia during cell migration. Taken together, these data suggest that ARHGAP29 is likely a RhoA GAP that regulates RhoA activity at the leading edge of the lamellipodia in migrating cells.

### ARHGAP29 regulates stress fiber maturation during cell migration

As a regulator of RhoA activity at the leading edge, ARHGAP29 would be perfectly suited to regulate the highly complex spatiotemporal dynamics of actin cytoskeleton at the lamellipodia. It is well established that Rac1-dependent formation of branched actin is a driving force for lamellipodia extension and cell migration. In contrast, the role of RhoA at the lamellipodia is much less understood. One of the RhoA functions could be to regulate leading edge localized linear actin filaments which interact with branched actin to create a functional lamellipodia (Hotulainen and Lappalainen, 2006). At the leading edge, linear actin polymerization is driven predominately by formins and originates from nascent, lamellipodia localized, focal adhesions (FAs). This linear actin is then crosslinked by α-actinin, to form non-contractile linear actin filaments called dorsal stress fibers (Fig. 3A). Dorsal stress fibers connect to another leading edge linear actin population known as transverse arcs (Hotulainen and Lappalainen, 2006; Kovac et al., 2013; Vallenius, 2013). Transverse arcs run parallel to the lamellipodia, are linear actin filaments co-crosslinked by both α-actinin and nmMyoII, and typically are not attached to focal adhesions (Fig. 3A). This results in a stable and contractile actin filament network which utilizes contractility to function as a base for the forces generated by lamellipodia branched actin (Fig. 3A) (Hotulainen and Lappalainen, 2006). Finally, it has been suggested that maturation of dorsal stress fibers and transverse arcs results in the formation of a third linear actin population, ventral stress fibers (Hotulainen and Lappalainen, 2006; Vallenius, 2013) (Fig. 3A). During this maturation process, dorsal stress fibers fuse with transverse arcs via a process that remains poorly understood. This creates an α-actinin and nmMyoII co-crosslinked transverse arcs that are attached to FAs (Fig. 3A). Maturation of these transverse arcs continues as α-actinin is replaced by nmMyoII and FAs rearrange, creating a ventral stress fibers crosslinked by nmMyoII that are oriented to run from the front to back of the cell, perpendicular to the leading edge. This process creates highly contractile ventral stress fibers that are responsible for lagging edge contraction (Fig. 3A) (Hotulainen and Lappalainen, 2006; Vallenius, 2013).

**Figure 3:**
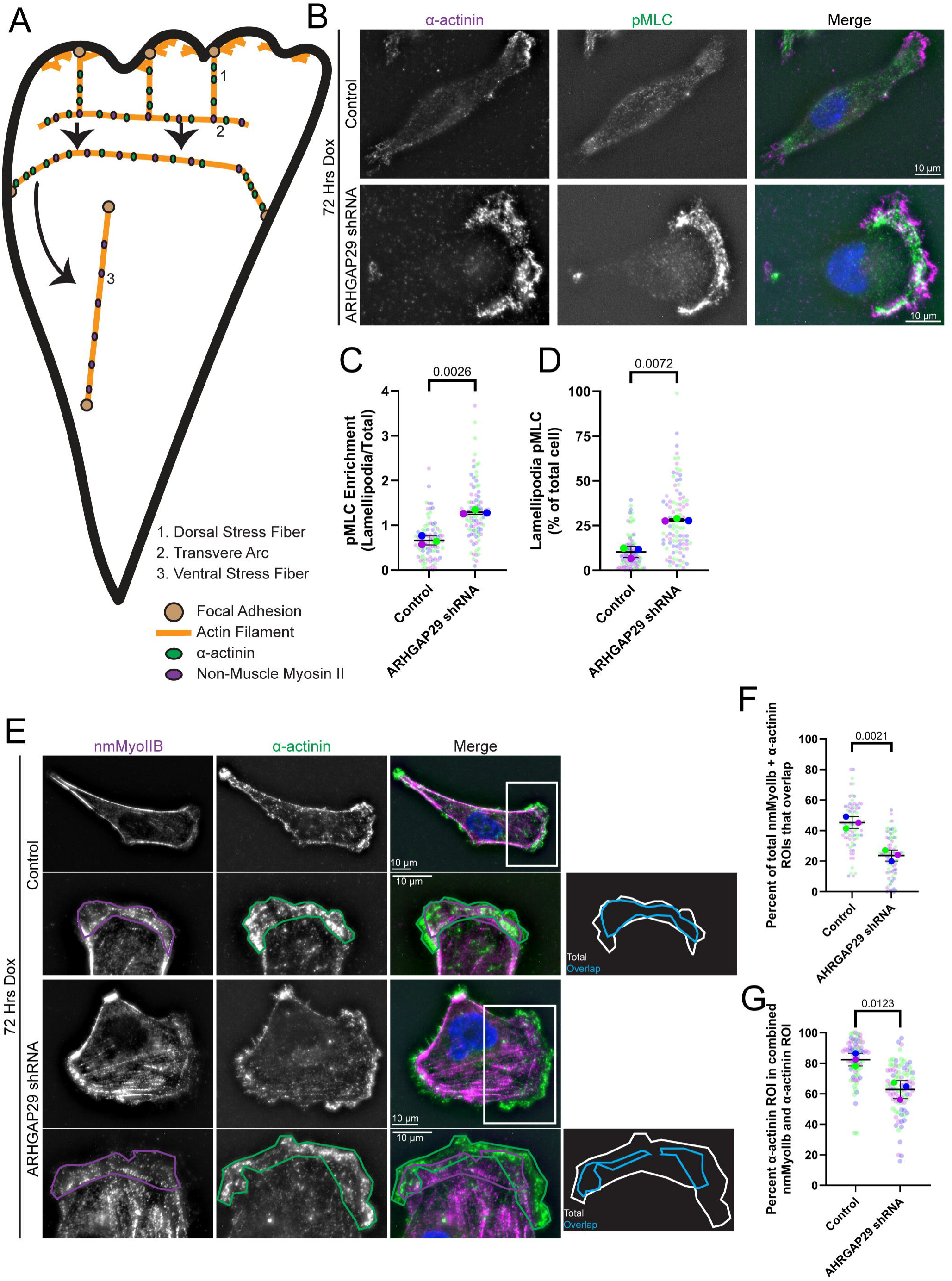
ARHGAP29 regulates stress fiber contractility and maturation. **(A)** Schematic showing stress fiber maturation. α-actinin cross linked dorsal stress fibers (1) polymerize from nascent focal adhesions at the leading edge where they connect to transverse arcs (2). Transverse arcs run parallel to the lamellipodia and are cross linked by α-actinin and nmMyoII. Transverse arc fusion with dorsal stress fibers results in the formation of ventral stress fibers (3) which become crosslinked by only nmMyoII and reorient to be perpendicular to the leading edge. **(B-D)** anti-α-actinin and anti-pMLC staining of control and ARHGAP29 shRNA cells treated with 72 hours of doxycycline. Quantification of pMLC enrichment **(C)** and percent of total anti-pMLC staining **(D)** in α-actinin ruffling defined lamellipodia. **(E-G)** anti-α-actinin and anti-nmMyoIIb staining of control and ARHGAP29 shRNA cells treated with 72 hours of doxycycline. White boxes define region of zoomed in panels. Green and Magenta ROIs define α-actinin and nmMyoIIb transverse arc regions respectively. White ROIs define total lamellipodia area (α-actinin and nmMyoIIb transverse arc regions merged area). Blue ROIs define overlapping area of α-actinin and nmMyoIIb transverse arcs. Quantifications showing percent of total lamellipodia area made up of overlapping α-actinin and nmMyoIIb transverse arcs **(F)** and percent of total lamellipodia area made up of α-actinin transverse arcs **(G).**

As nmMyoII crosslinked filaments, transverse arcs are subject to regulation of contractility by RhoA-dependent activation of ROCK kinase. ROCK phosphorylates myosin light chain (MLC), causing nmMyoII activation and actomyosin contractility (Julian and Olson, 2014). As a leading edge RhoA GAP, ARHGAP29 might be involved in regulating transverse arc contractility, thus, regulating leading edge contractility and function. To test this possibility, we analyzed leading edge linear actin filaments by co-staining ARHGAP29 KD cells with anti-α-actinin and anti-phospho-MLC (pMLC) antibodies. At the leading edge, control cells were observed to have strong α-actinin signal with minimal pMLC staining. Instead, control cell pMLC signal was largely seen in the cytoplasm, likely relating to ventral stress fiber populations (Fig. 3B). In contrast, ARHGAP29 KD cells displayed an increase in pMLC signal at the lamellipodia (Fig. 3B-D). These results suggest that, as a leading edge RhoA GAP, ARHGAP29 may inhibit contractility of the transverse arcs.

Since ARHGAP29 loss increased transverse arc contractility, we wanted to investigate how ARHGAP29 might be regulating the process of dorsal stress fiber and transverse arc maturation, as well as ventral stress fiber formation. As such, we stained control and ARHGAP29 KD cells with α-actinin and nmMyoIIB antibodies. Transverse arcs were then defined as α-actinin and/or nmMyoIIB positive filaments running parallel to the ruffling lamellipodia. In control cells, lamellipodia α-actinin and nmMyoIIB largely overlapped, as both markers decorated the same transverse arcs (Fig. 3E). In ARHGAP29 KD cells, while some transverse arcs co-stained with α-actinin and nmMyoIIB antibodies, nmMyoIIB-only arcs (without α-actinin) appear to be more numerous, starting in the lamellipodia and extending more proximally toward the cell center (Fig. 3E). To further investigate this observation, the area of staining with either α-actinin or nmMyoIIB antibodies was measured by drawing a region of interest (ROI) from the leading edge lamellipodia staining to the most proximal transverse arc. The area of lamellipodia positive for either α-actinin or nmMyoIIB antibodies was calculated by merging the α-actinin and nmMyoIIb ROIs (Total Area) and area that contained both the α-actinin and nmMyoIIb staining was defined as Overlap Area (Fig. 3E ROI overlays). Using these measurements, we found that ARHGAP29 KD cells had a lower percent of total lamellipodia area occupied by Overlap Area as compared to control cells (Fig. 3F). Furthermore, the decrease in Overlap Area was identified as being a result of less α-actinin area in the total area of the lamellipodia (Fig. 3G). Thus, ARHGAP29 KD cells contain less transverse arcs co-stained by both α-actinin and nmMyoIIb while having more transverse arcs containing only nmMyoIIb. This indicates a defect in the maturation of transverse arcs into ventral stress fibers as a result of increased contractility and nmMyoII activation at the lamellipodia. Additionally, live timelapse imaging showed that ARGHAP29 KD cells have increased transverse arcs accumulating at the lamellipodia (Video 1-2). Thus, our data indicates that ARGHAP29 also regulates proper stress fiber maturation through inhibition of RhoA, allowing for leading edge ruffling and establishment of front-to-back polarity.

### ARHGAP29 RhoGAP domain interacts with Rap2

ARHGAP29 has been reported to interact with the small GTPase Rap2 (Myagmar et al., 2005; Neumann et al., 2025). However, it remains to be understood how this interaction is mediated. The Rap2 and ARHGAP29 interaction might serve multiple purposes. It is possible that Rap2 can regulate ARHGAP29 by either mediating its activation or subcellular localization. Alternatively, since Rap2 is also a small monomeric GTPase, it is possible that ARHGAP29 may function as a GAP for Rap2. Indeed, it is now well established that GAPs can be promiscuous and often regulate multiple GTPases (Müller et al., 2020).

To start dissecting how ARHGAP29 functions we investigated the ability of the ARHGAP29 C1-RhoGAP domain to interact with RhoA and Rap2. To that end, we first turned to AlphaFold-3 to model the interactions between RhoA, Rap2, and the ARHGAP29 C1-RhoGAP domain. AlphaFold-3 predictions indicated strong possibility that both GTPases interact with the C1-RhoGAP domain. Positional Alignment Error (PAE) plots suggest high confidence in the RhoA interaction specifically with RhoGAP domain (Fig. S3A). Notably this interaction had many predicted contacts between the GTP binding pockets and the RhoGAP domain (Fig. 4A). Specifically, the RhoA catalytic residue Q63 was predicted to interact with the arginine finger (R707) of the RhoGAP domain as would be expected for a GTPase interaction with its GAP. Additionally, RhoA GTPase formed key hydrogen bonds on conserved residues and the C-terminus of RhoA was predicted to also interact with the RhoGAP domain (Fig. 4A). Surprisingly, PAE plots suggested that Rap2 could also interact with the ARHGAP29 RhoGAP domain (Fig. S3B). However, this interaction was observed to contain less contacts around the Rap2 GTP binding pocket (Fig. 4A). Additionally, the only hydrogen bond predicted to form was at Rap2 D92, an interaction also observed in the RhoA and RhoGAP complex (Fig. 4A). Taken together, the interaction modeling is consistent with data suggesting that ARHGAP29 is GAP for RhoA. Additionally, AlphaFold-3 suggests that C1-RhoGAP domain also binds to Rap2, although the binding affinity to Rap2 is likely lower then to RhoA due to fewer predicted contacts between C1-RhoGAP and Rap2.

**Figure 4:**
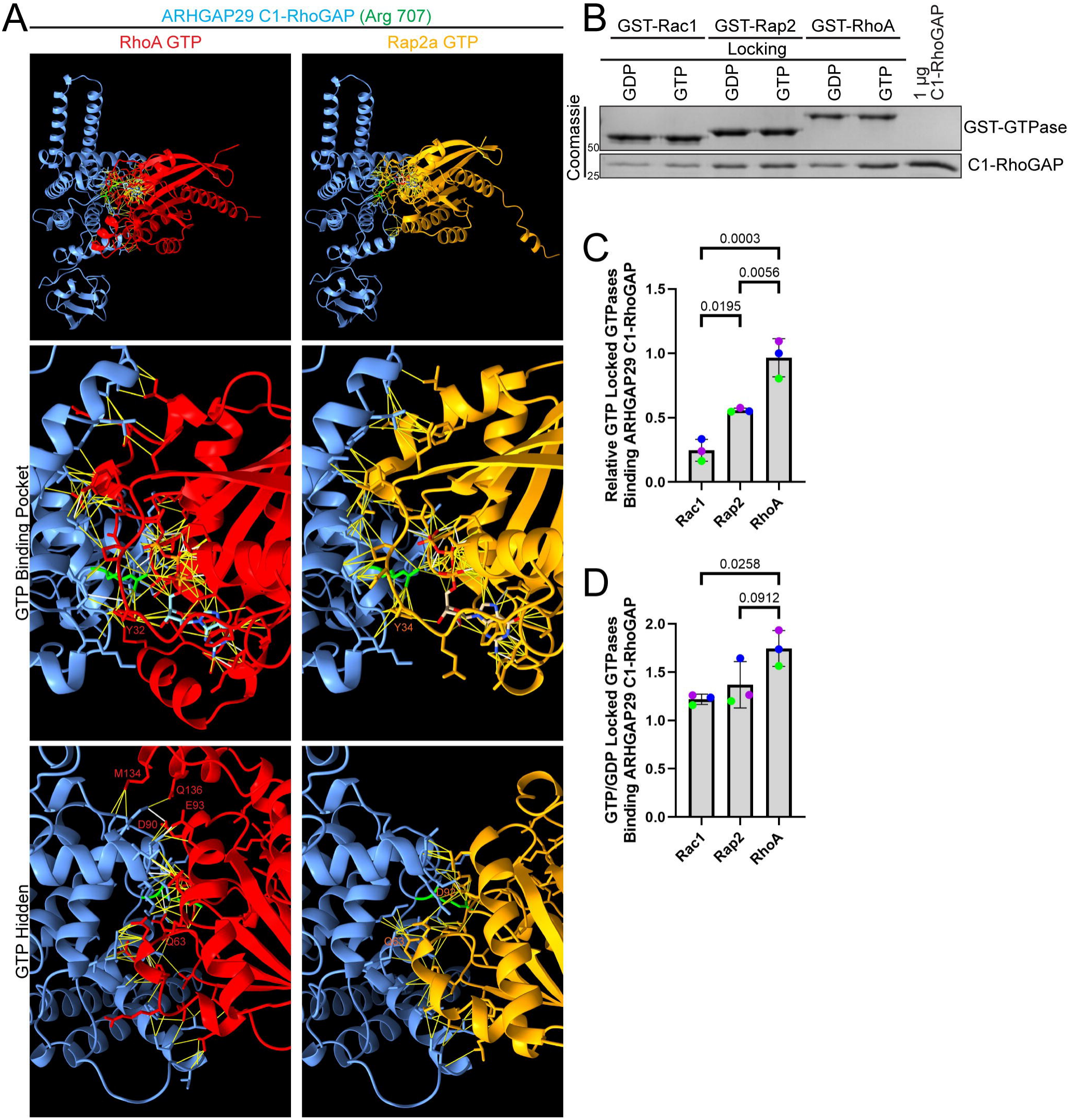
ARHGA29 C1-RhoGAP domain binds RhoA and Rap2. **(A)** Alphafold predictive modeling of RhoA-GTP and Rap2a-GTP binding the ARHGAP29 C1-RhoGAP domain visualized in ChimeraX. Yellow lines represent predicted contacts between non-self-molecules. White lines represent predicted hydrogen bonds between non-self-molecules. **(B-D)** Coomassie stained gel showing pulldown of GDP and non-hydrolyzable GTP analog locked GST-Rac1, GST-Rap2a, and GST-RhoA binding the ARHGAP29 C1-RhoGAP domain. Quantifications normalized to the quantity of GTPase present in pulldown showing relative ARHGAP29 C1-RhoGAP binding of GTP locked GTPases **(C)** and GTP/GDP ratio of GTPases binding ARHGAP29 C1-RhoGAP **(D).**

Since the *in silico* modeling predicted interaction of RhoA and Rap2 with the ARGHAP29 C1-RhoGAP domain, we next tested these findings by using glutathione (GST) bead pulldown assays to analyze the binding between recombinant purified GST-RhoA or GST-Rap2a with purified C1-RhoGAP. If C1-RhoGAP is a GAP for Rap2 or RhoA, one would expect it to preferentially bind to GTP-loaded Rap2/RhoA. As such, GST tagged GTPases were locked with either GDP or a non-hydolyzable GTP analog. GTP or GDP locked GST-Rap2a and GST-RhoA were then mixed with purified ARHGAP29 C1-RhoGAP domain. GST-Rac1 was also used as a negative control since it has been shown that ARHGAP219 does not function as a GAP for Rac1 (Saras et al., 1997; Xu et al., 2011; Müller et al., 2020). Pulling on GST showed that GST-Rap2, and GST-RhoA could both bind to the ARHGAP29 C1-RhoGAP domain in a GTP dependent manner, with RhoA binding better than Rap2. Importantly, Rac1 displayed low binding to C1-RhoGAP (Fig. 4B-C). Additionally, C1-RhoGAP displayed no preference for nucleotide status of GST-Rac1 (Fig. 4D). All these data are fully consistent with ARHGAP29 not involved in directly regulating Rac1. The C1-RhoGAP displayed a preference for GTP-loaded GST-RhoA (indication of it being GAP for RhoA). This preference was also observed, though at a smaller magnitude, for C1-RhoGAP binding GTP-loaded Rap2 (Fig. 4D). Recent *in silico* modeling has suggested that RhoA is the only GTPase that interacts with ARGHAP29 C1-RhoGAP domain (Kouchi and Kojima, 2025). Our *in silico* modeling and *in vitro* binding assays suggest that while RhoA is a preferential target of the C1-RhoGAP domain, it can also bind to Rap2. Additionally, both of these GTPases bind with a preference for their GTP-loaded state, suggesting that ARHGAP29 can potentially be a GAP for both RhoA and Rap2. However, the difference in *in silico* modeling between RhoA and Rap2 C1-RhoGAP raises the need for further investigation of the mechanism behind the ARHGAP29-Rap2 interaction.

### Dimerization via F-Bar domain is required for ARHGAP29 binding to Rap2

While our initial modeling promotes the idea of Rap2 and RhoA both interact with the ARHGAP29 RhoGAP domain, we wanted to further understand how the other ARHGAP29 domains might affect this interaction. ARHGAP29 contains an F-Bar domain located N-terminally of the C1 and RhoGAP domains (Fig. 2A). F-Bar domains have been associated with lamellipodia localized proteins through their sensing and binding of membrane curvature (Snider et al., 2021). However, in order to bind membranes, F-Bar domains need to dimerize and create a charged, concave surface which binds a convex membrane surface (Becalska Agata et al., 2013; Snider et al., 2021). Additionally, F-Bar containing proteins also often oligomerize, thus creating large scaffolds that can bend membranes and recruit multiple other proteins involved in regulating membrane and cytoskeleton dynamics (McDonald et al., 2015; Snider et al., 2020). Dimerization or oligomerization of F-Bar domains presents an interesting possibility where an ARHGAP29 dimer or oligomer could simultaneously interact with both RhoA and Rap2.

To test this hypothesis, we again first used AlphaFold-3 to model full length ARHGAP29 (FL-ARHGAP29) dimerization. As shown in the supplemental figure 4A, AlphaFold-3 predicted that FL-ARHGAP29 forms a dimer mediated by its F-Bar domain. These interactions created the standard concave surface expected of an F-Bar dimer capable of binding the membrane (Fig. S4A). Notably, AlphaFold-3 predictions were of low confidence, specifically regarding localization of Intrinsically disordered regions (IDR) (Fig. S4B). While the low confidence prediction was likely largely influenced by the IDR in FL-ARHGAP29, predictions were still confident in the F-Bar domain interactions, grouping the F-Bar domains together as one domain when viewing the model by PAE domains (Fig. S4B-C). To confirm this prediction, we next wanted to test if ARHGAP29 can dimerize or oligomerize in a cell. As such, we created a HA-GFP-ARHGAP29 WT construct and HA-GFP-ARHGAP29 construct with deletion of the F-Bar domain (ΔF-Bar). Constructs were overexpressed in HEK 293FT cells. Cells were lysed and lysate was fractionated on a sucrose gradient to separate proteins/protein complexes based on their size. HA-GFP-ARHGAP29 WT was observed to travel into higher concentrations of sucrose as compared to HA-GFP-ARHGAP29 ΔF-Bar, suggesting that HA-GFP-ARHGAP29 forms a bigger complex, presumably ARHGAP29 dimers or oligomers (Fig. S4C-D). Importantly, HA-GFP-ARHGAP29 WT treated with SDS to denature proteins and prevent ARHGAP29 dimer/oligomer formation stayed in lower concentrations of sucrose, similar to the HA-GFP-ARHGAP29 ΔF-Bar construct (Fig. S4C-D). This indicates that the retention of HA-GFP-ARHGAP29 ΔF-Bar at lower sucrose concentrations was not as a result of smaller protein size that resulted from the F-Bar domain deletion but rather due to ARHGAP29 ΔF-Bar inability to dimerize/oligomerize. In combination with our *in silico* modeling, these data suggest that ARHGAP29 is capable of dimerizing through its F-Bar domain.

Since ARHGAP29 is capable of dimerizing, we wanted to see how the dimerization of FL-ARHGAP29 might affect binding to Rap2 and RhoA GTPases. We first tested this idea by returning to AlphaFold-3 predictive modeling of an ARGHAP29 dimer with RhoA, and with Rap2 independently. Like the FL-ARGHAP29 dimer model, AlphaFold returned low confidence scores for these models, likely due to the large quantity of IDR in ARHGAP29. However, across all models, PAE plots demonstrate high confidence in the formation of F-Bar domain dimers and the interaction of the RhoA and Rap2 GTPases with the RhoGAP domain (Fig. S5A-B). First, modeling the interaction of RhoA protein with the FL-ARHGAP29 dimer showed a similar (as compared to RhoA binding to C1-RhoGAP domain only) interaction with the C1-RhoGAP domain with the catalytic residue, Q63E, contacting the ARHGAP29 arginine finger (Fig. 5A, 4A). Although RhoA was observed to contact a few additional residues at the ARHGAP 29 C-terminus (Fig. 5A yellow circle), the majority of interactions appear to be mediated exclusively by RhoGAP domain. Modeling the interaction of Rap2 with the ARHGAP29 dimer also showed Rap2 predicted interactions with the RhoGAP domain. Interestingly, Rap2 also was predicted to make additional extensive contacts with the concave surface of the F-Bar domain (Fig. 5A, white circle), as well as C-terminally located ARGHAP29 residues. Modeling these interactions with unique coloring for each FL-ARHGAP29 subunit of the ARHGAP29 dimer showed that RhoA binding the FL-ARHGAP29 dimer makes most contacts with the residues present in one ARGHAP29 subunit (Fig 5B yellow circle). In contrast, Rap2 appears to interact with both dimer subunits, one subunit containing all C1-RhoGAP interactions and the other subunit containing most of interactions outside C1-RhoGAP domain. Specifically, Rap2 was predicted to interact with the F-Bar domain (Fig. 5B white circle) and C-terminally localized ARHGAP29 residues (Fig. 5B red circle) of the subunit not mediating the RhoGAP domain and Ra2 interaction. This predicted interaction with both dimer subunits suggests that dimerization of FL-ARHGAP29 enhances Rap2 binding.

**Figure 5:**
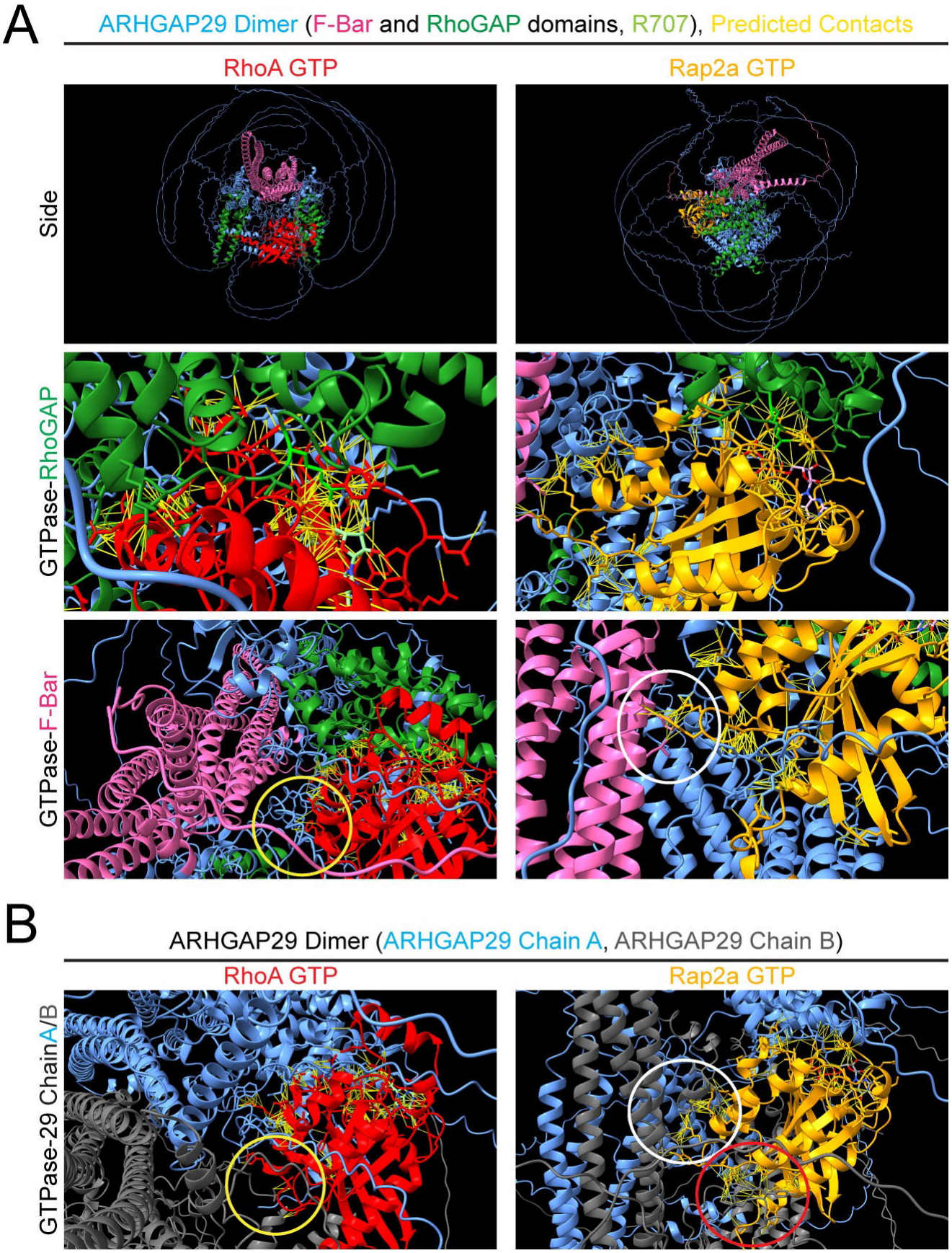
RhoA and Rap2 bind an ARHGAP29 homodimer modeling. **(A-B)** Alphafold predictive modeling of an ARHGAP29 homodimer binding RhoA-GTP (red), Rap2a-GTP (yellow), and RhoA-GTP and Rap2a-GTP. Yellow lines represent predicted contacts between non-self-molecules. White lines represent predicted hydrogen bonds between non-self-molecules. **(A)** For each of the three models, ARHGAP29 is colored blue with F-Bar domain colored pink and RhoGAP domain colored green. Yellow circle highlights RhoA-GTP predicted contacts with ARHGAP29 C-term, white circle highlights Rap2a-GTP predicted contacts with the F-Bar domain. **(B)** ARHGAP29 protein monomers colored independently (Chain A blue, Chain B grey). GTPases oriented to interact with RhoGAP domain of ARHGAP29 Chain A. Yellow circle highlights predicted contacts of RhoA-GTP with ARHGAP29 Chain B C-term. White and red circles show predicted contacts of Rap2a-GTP with ARHGAP29 Chain B F-Bar domain and ARHGAP29 Chain B C-term respectively.

These aforementioned models suggest that FL-ARHGAP29 interactions with RhoA and Rap2 might behave differently than interactions with solely the C1-RhoGAP recombinant protein. Accordingly, we overexpressed full-length HA-GFP-ARHGAP29 in HEK 293FT cells and performed binding assays using GDP or non-hydrolysable GTP analog loaded GST-RhoA and GST-Rap2. Opposite of ARHGAP29 C1-RhoGAP domain binding assays, GTP loaded GST-Rap2 was observed to bind better to HA-GFP-ARHGAP29 than GTP loaded GST-RhoA (Fig. 6A-B, Fig 4B-D). Additionally, GST-Rap2 was found to bind HA-GFP-ARHGAP29 in a GTP dependent manner (Fig. 6A-B). These data are consistent with our modeling predictions that Rap2 preferentially interacts with ARHGAP29 dimer due to its additional contacts with the F-Bar domain. In contrast, RhoA appears to bind exclusively to the RhoGAP domain and so could interact with both an ARHGAP29 monomer and an ARHGAP29 dimer.

**Figure 6:**
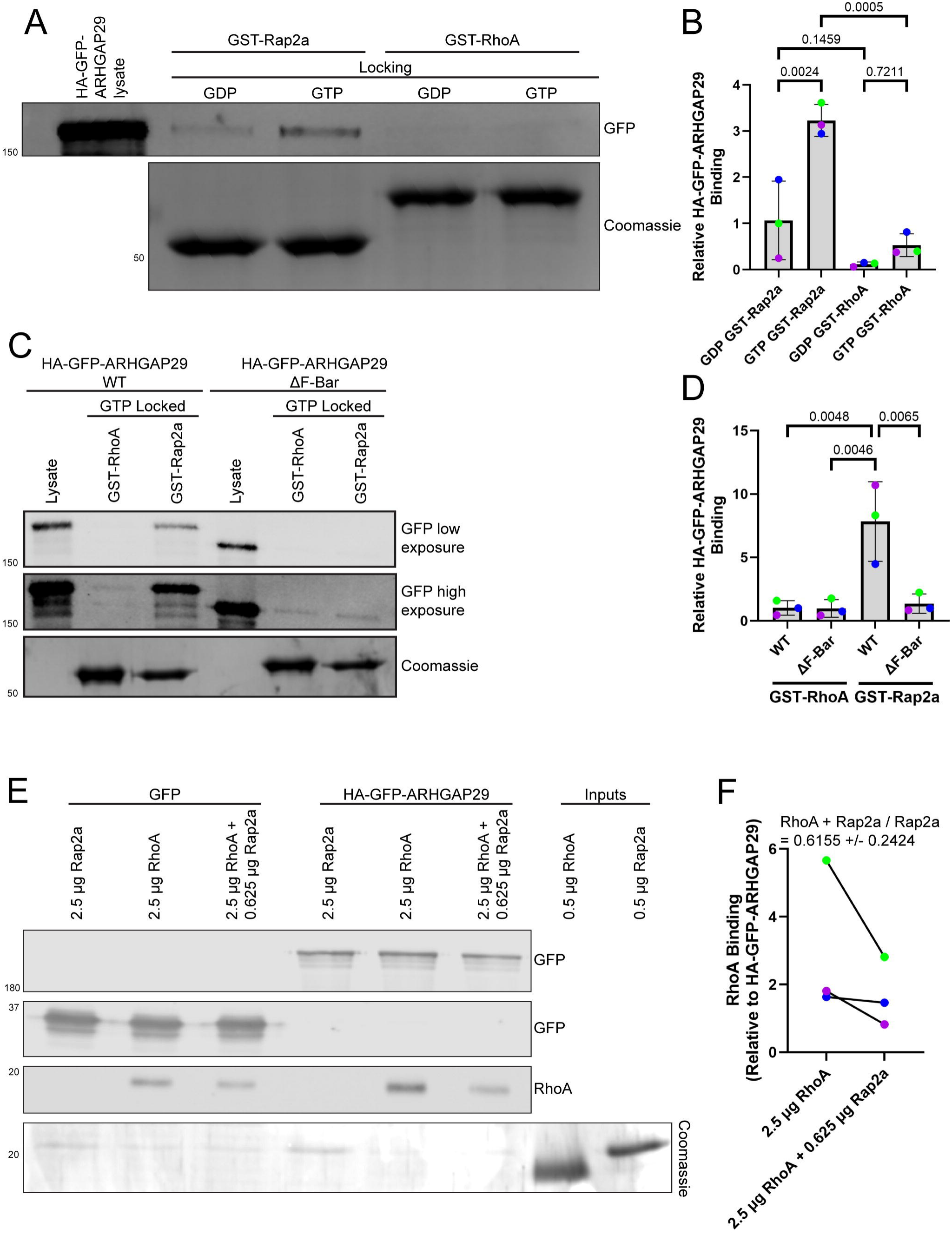
ARHGAP29 interaction with Rap2 is F-Bar domain dependent. **(A-B)** GST-GTPase binding of ARHGAP29. GST-Rap2a and GST-RhoA were loaded with GDP or a non-hydrolysable GTP analog and mixed with lysate from HEK 293FT cells transfected with HA-GFP-ARHGAP29. GST-GTPase binding of ARHGAP29 was assessed by western blot and Coomassie staining was used to ensure equal loading of GTPases into the lysate **(A).** Quantification showing the relative (to GDP loaded GST-Rap2a median) binding of GDP and non-hydrolysable GTP analog locked GST-Rap2a and GST-RhoA binding HA-GFP-ARHGAP29, normalized to the lysate input. **(C-D)** GST-GTPase binding of ARHGAP29 WT and ΔF-Bar. GST-Rap2a and GST-RhoA were loaded with a non-hydrolysable GTP analog and mixed with lysate from HEK 293FT cells transfected with HA-GFP-ARHGAP29 WT or HA-GFP-ARHGAP29 ΔF-Bar. GST-GTPase binding of ARHGAP29 was assessed by western blot and Coomassie staining was used to ensure equal loading of GTPases into the lysate **(C).** Quantification showing the relative (to GST-RhoA binding HA-GFP-ARHGAP29 WT median) binding of HA-GFP-ARHGAP29 WT and HA-GFP-ARHGAP29 ΔF-Bar normalized to the lysate input. **(E-F)** Purified GFP and HA-GFP-ARHGAP29 binding Rap2a, RhoA, and RhoA and Rap2a. GTPases were locked with a non-hydrolysable GTP analog and mixed with GFP or HA-GFP-ARHGAP29. Rap2 binding was assessed by Coomassie staining and RhoA binding was assessed by western blot. **(F)** Quantification showing RhoA binding normalized to HA-GFP-ARHGAP29 in RhoA and RhoA + Rap2a conditions.

F-Bar domains have been previously shown to be autoinhibitory of GAPs binding to a GTPase (de Kreuk et al., 2013), presumably by blocking access to the GAP domain. Additionally, because our FL-ARHGAP29 modeling and dimerization experiments suggest that ARHGAP29 dimerizes via F-Bar domain (Fig. S4A-E), we hypothesized that the F-Bar domain dimerization is required for efficient ARHGAP29 binding to Rap2 and might prevent RhoA binding. To test this hypothesis, HA-GFP-ARHGAP29 ΔF-Bar and HA-GFP-ARHGAP29 WT were overexpressed in HEK 293FT cells and binding assays were performed with non-hydrolysable GTP analog loaded GST-RhoA and GST-Rap2. While low-level binding was again observed with GST-RhoA, there was no difference in binding between GST-RhoA and HA-GFP-ARHGAP29 WT and GST-RhoA HA-GFP-ARHGAP29 ΔF-Bar (Fig. 6C-D). Conversely, GST-Rap2 binding was found to be dependent on the ARHGAP29 F-Bar domain as most GST-Rap2 binding of HA-GFP-ARHGAP29 was lost upon deletion of the F-Bar domain (Fig. 6C-D). Thus, Rap2 interaction is reliant on the existence of the ARHGAP29 F-Bar domain.

F-BAR domain dependent interactions could be explained by the need of Rap2 to interact with an ARHGAP29 dimer as suggested by our *in silico* modeling. The alternative possibility is that Rap2 binds FL-ARHGAP29 via F-Bar domain and not at the RhoGAP domain as modeling and ARHGAP29 C1-RhoGAP domain binding assays predicted. To test these possibilities, we performed Rap2 and RhoA co-binding assays with ARHGAP29. As ARHGAP29 is a RhoA GAP, RhoA must bind at the ARHGAP29 RhoGAP domain. If Rap2 also binds at the RhoGAP domain, it should compete with RhoA binding of ARHGAP29. To that end, we purified GFP and GFP-ARHGAP29 from HEK 293FT cells. Rap2, RhoA, or RhoA and Rap2 were locked with a non-hydrolysable GTP analog and added to purified GFP or GFP-ARHGAP29 to assess binding. Notably, as with our binding from ARHGAP29 overexpressing lysates, Rap2 bound better to FL-ARHGAP29 (presumably in dimer form) than RhoA, since Rap2 but not RhoA binding was able to be visualized by Coomassie staining (Fig. 6E). Additionally, combining RhoA and Rap2 resulted in decreased RhoA binding of ARHGAP29 as compared to RhoA alone binding ARHGAP29 (Fig. 6E-F), showing a competition between RhoA and Rap2 for binding to ARHGAP29. This suggests that Rap2 and RhoA binding sites overlap, presumably at the ARHGAP29 RhoGAP domain. Thus, with *in silico* modeling and *in vitro* binding assays, we conclude that Rap2 binds ARHGAP29 at the RhoGAP domain, but that this interaction is stabilized by additional contacts with the F-Bar domain in an ARHGAP29 dimer dependent manner.

### Rap2 promotes ARHGAP29 oligomerization

Rap2 competition with RhoA for binding of ARHGAP29 seems to suggest that Rap2 should inhibit ARHGAP29-dependent inactivation of RhoA. However, we have previously reported that Rap2 is necessary for RhoA inactivation (Neumann et al., 2025). As such, we thought to explore the mechanisms of how Rap2 binding to ARHGAP29 might promote ARHGAP29-dependent inactivation of RhoA. It has been previously shown that F-Bar domain containing protein dimers can associate laterally and tip-to-tip to form dimer-based oligomers (McDonald et al., 2015; McDonald et al., 2016; Snider et al., 2021). As such, we hypothesized that by binding to an ARHGAP29 dimer, Rap2 might stabilize ARHGAP29 dimers and consequently promote formation of ARHGAP29 oligomeric structures at the lamellipodia. To test this hypothesis, we overexpressed GFP-Rap2a and separated lysate on a sucrose gradient to analyze dimerization/oligomerization of endogenous ARHGAP29. Consistent with our hypothesis that Rap2 promotes dimerization/oligomerization, overexpression of GFP-Rap2a resulted in a shift of ARHGAP29 signal to higher sucrose concentrations as compared to control cells (Fig. 7A-B).

**Figure 7:**
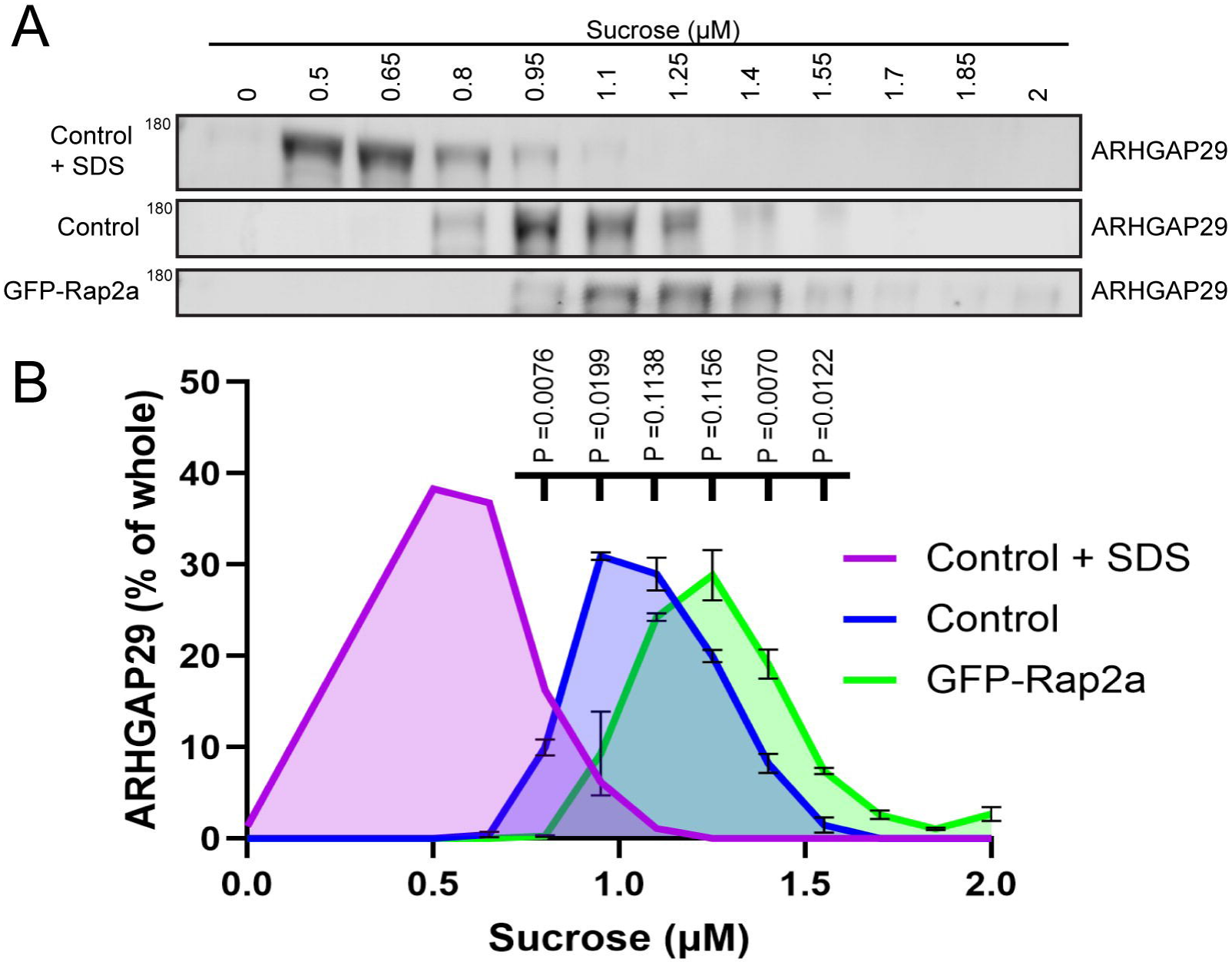
Rap2 mediates ARHGAP29 oligomerization. **(A-B)** Lysate from control, GFP-Rap2a overexpressing, and control cell lysate treated with SDS were loaded on a sucrose gradient. Fractions were collected from the gradient and endogenous ARHGAP29 quantity in each fraction was assessed by western blot. Quantification of percent of total ARHGAP29 in each fraction (Error bars represent SEM, P values represent t-tests from each individual sucrose concentration) **(B)**. **(C-D)** anti-ARHGAP29 staining with phalloidin (control cells) or GFP-Rap2a (GFP-Rap2a overexpressing cells). Quantification of ARHGAP29 enrichment in actin ruffles **(F).**

Notably, cell lysate treated with SDS to prevent protein interaction displayed ARHGAP29 accumulation in the low-density sucrose fractions, suggesting these fractions represent monomeric ARHGAP29. Control cells displayed ARHGAP29 in fractions with higher sucrose concentration than the SDS treated cells, indicating that this ARHGAP29 population likely represents combination of ARHGAP29 monomers, dimers and oligomers. The further shift of ARHGAP29 to higher sucrose concentrations upon GFP-Rap2a overexpression suggests the increased presence of ARHGAP29 in oligomerized state. These data are consistent with our hypothesis that that Rap2 binding to ARHGAP29 dimer likely stabilizes and/or drives ARHGAP29 association into larger oligomeric complexes.

As F-Bar domain oligomerization is membrane dependent (McDonald et al., 2015), it is predicted that an increase in ARHGAP29 dimerization/oligomerization should correlate with an increase in lamellipodia ruffle localization. Thus, we used IF to test ARHGAP29 localization in control and GFP-Rap2a overexpressing cells. We observed an increase in enrichment of ARHGAP29 at the lamellipodia in GFP-Rap2a overexpressing cells as compared to control cells (Fig. 7C-D). Taken together, these data suggest that Rap2 helps regulate ARHGAP29 self-association into dimers/oligomers at lamellipodia ruffles. Additionally, since we have shown that Rap2 is necessary for RhoA inactivation at the lamellipodia, we propose that the ARHGAP29 is not capable functioning as RhoA GAP alone. Instead, it is likely that Rap2 binding increases ARHGAP29 dimerization/oligomerization which is necessary for localization of ARHGAP29 GAP activity at the lamellipodia. This model aligns with data that FL-ARHGAP29 from lysate minimally binds RhoA (Fig. 6C-D), as this binding then likely requires larger and membrane-associated ARHGAP29 structures stabilized by Rap2.

### ARHGAP29 is a Rap2 GAP

As Rap2 interacts with the ARHGAP29 RhoGAP domain, we next wondered whether ARHGAP29 may also serve as a GAP for Rap2. This type of interaction would ensure that Rap2-induced dimerization/oligomerization of ARHGAP29 may be temporally controlled, since eventually ARHGAP29 would inactivate Rap2, resulting in its dissociation from ARHGAP29. To that end, we repeated our GAP assay with the C1-RhoGAP domain of ARHGAP29 and Rap2. Addition of the C1-RhoGAP domain increased Rap2 free phosphate production (Fig. 8A-B), indicating that the ARHGAP29 RhoGAP domain functions as a Rap2 GAP. Importantly, ARHGAP29 would appear to be a slower GAP for Rap2 as compared to RhoA (Fig. 2D, 8B), thus, allowing it to function as a RhoA GAP before inactivation of Rap2 and dissociation of ARHGAP29 oligomers. This type of interaction would be key to ensure the highly dynamic RhoA activation/inactivation cycle regulated by ARHGAP29 at the lamellipodia during cell migration.

**Figure 8:**
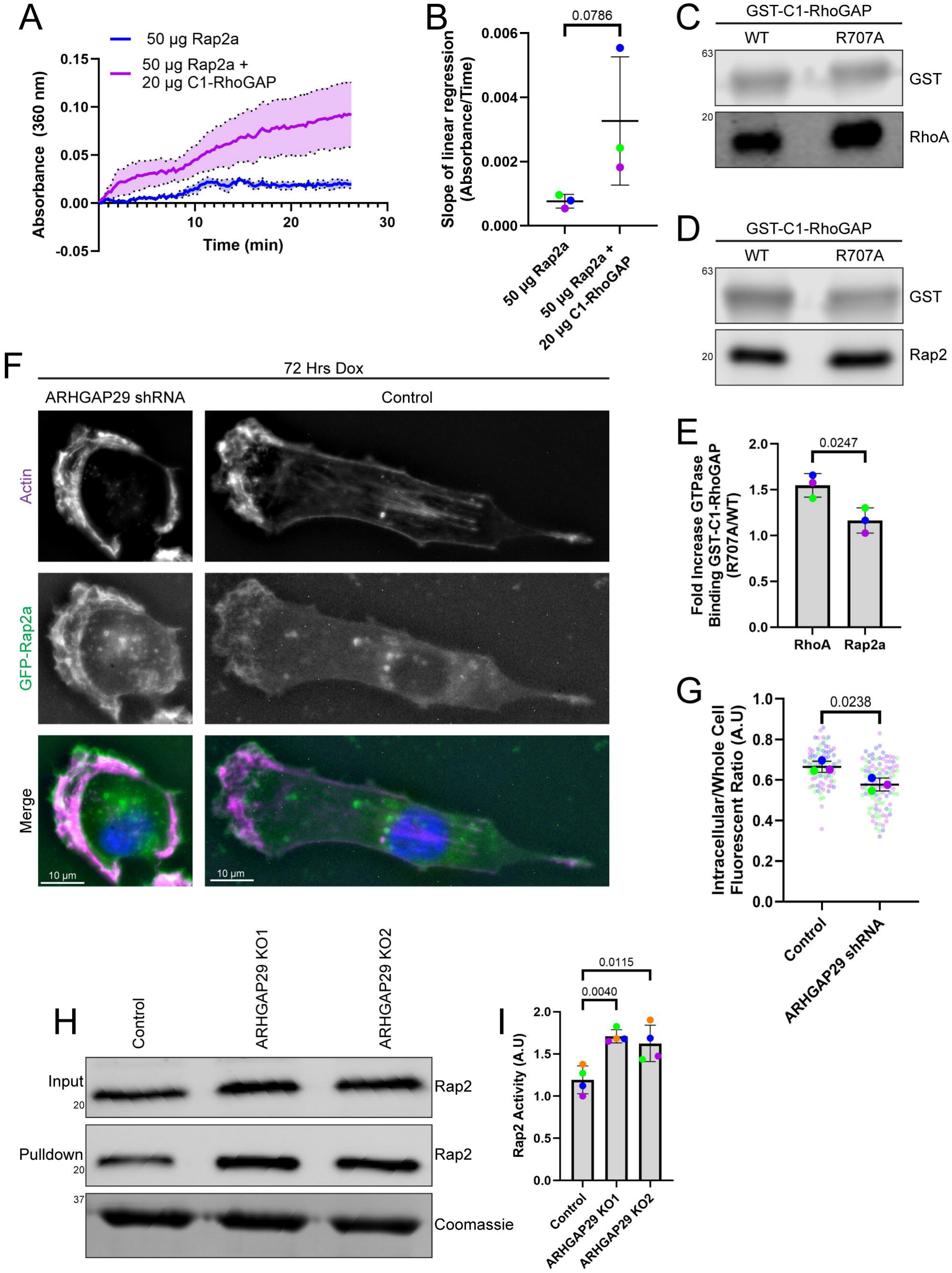
ARHGAP29 is a Rap2 GAP. **(A-B)** ARHGAP29 C1-RhoGAP domain GAP assay on Rap2a. Assay measures increase in absorbance at 360nm upon free phosphate generation across 3 replicates. Error represents SEM. Quantification of speed of GTP hydrolysis reaction (slope of linear regression fit to each replicate) (B). **(C-E)** ARHGAP29 GST-C1-RhoGAP domain arginine finger mutants binding RhoA **(C)** and Rap2a **(D)**. GTPases binding the GST-C1-RhoGAP domain was assessed by western blotting for GTPases and GST (E). **(F-G)** Phalloidin staining of control and ARHGAP29 KD cells overexpressing GFP-Rap2a treated with doxycycline for 72 hours. Quantification of membrane localized GFP-Rap2a as compared to whole cell GFP-Rap2a (G). **(H-I)** GST-RalGDS pulldown assay using lysate from control and ARHGAP29 KO cells. Rap2 binding GST-RalGDS was assessed by western blot and Coomassie staining was used to confirm the presence pf GST-RalDS. Quantification of Rap2 activity from GST-RalGDS pulldown normalized to Rap2 levels from lysate control.

To further assess the ability for ARHGAP29 to function as a Rap2 GAP assay, the ARHGAP29 C1-RhoGAP domain was mutated at the proposed arginine finger residue in the RhoGAP domain (R707A). In RhoGAPs, arginine fingers are an arginine residue side-chain that is inserted into the GTPase GTP-binding pocket. The arginine finger then functions to stimulate GTP hydrolysis (Rittinger et al., 1997; Graham et al., 2002). Arginine finger mutations in RabGAPs can increase GAP binding to its target Rab (Haas et al., 2005). Accordingly, we performed *in vitro* binding assays using GST-C1-RhoGAP-R707A with RhoA and Rap2 to further confirm the role of ARHGAP29 as a Rap2 GAP. Rap2 or RhoA loaded with a non-hydrolysable GTP analog were mixed with WT GST-C1-RhoGAP or GST-C1-RhoGAP-R707A and binding between Rap2 or RhoA and GST-C1-RhoGAP was analyzed using glutathione bead pull-down assays. RhoA was observed to bind more to the GST-C1-RhoGAP-R707A as compared to the WT GST-C1-RhoGAP (Fig. 8 C,E). Notably, Rap2 was also observed to have increased binding to the GST-C1-RhoGAP-R707A (Fig. 8D,E), further suggesting that ARHGAP29 is a GAP for both RhoA and Rap2. However, the increased binding of Rap2 to the GST-C1-RhoGAP-R707A was notably less as compared to RhoA (Fig. 8E). This algins with our previous GAP assays showing that the ARHGAP29 C1-RhoGAP has a higher rate of RhoA GTP hydrolysis as compared to Rap2 (Fig. 2D, 8B). These experiments suggest that, though a stronger GAP for RhoA, *in vitro* ARHGAP29 is a GAP for both, Rap2 and RhoA.

While our data suggest that ARHGAP29 may be a GAP for Rap2, all these experiments were done in vitro using only the C1-RhoGAP domain or ARHGAP29. Thus, it remains unclear whether ARHGAP29 actually functions as Rap2 GAP in cells. Accordingly, we analyzed the levels of active Rap2 in control and ARHGAP29 KD cells. We previously reported that GTP-bound (active) Rap2 localizes at the lamellipodia plasma membrane, while GDP-bound (inactive) Rap2 is predominately cytosolic or associated with endosomes (Duncan et al., 2022; Neumann et al., 2025). As such, to determine the extent of Rap2 activation, we measured the levels of GFP-Rap2a membrane localization in control and ARHGAP29 KD cells. We have previously shown that this measurements correlates with Rap2 activity (Duncan et al., 2022; Neumann et al., 2025). Upon depletion of ARHGAP29, GFP-Rap2a was observed to have increased plasma membrane localization, indicating increased Rap2 activation (Fig. 8F-G).

Additionally, we performed active Rap2 pull-down assays and observed increased endogenous Rap2 activation in ARHGAP29 KO cells as compared to control cells (Fig. 8H-I). All these data show that depletion of ARHGAP29 leads to an increase in active Rap2 levels and are consistent with ARHGAP29 functioning as a Rap2 GAP.

## DISCUSSION

### ARHGAP29 is a regulator of leading edge dynamics and stress fiber maturation

It is now well established that the formation and maintenance of front-to-back polarity plays a key role in mediating cell migration. This study demonstrates that ARHGAP29 depletion results in front-to-back polarity defects. Interestingly, ARHGAP29 does not appear to be absolutely required for front-to-back polarity formation since ARHGAP29 KO and KD cells can still form ruffling lamellipodia. What appears to be affected is cell ability to maintain and regulate lamellipodia. Indeed, we found that ARHGAP29 KO does not affect migration speed but dramatically decreases migration directionality. This decrease in directionality would be consistent with defects in cell ability to maintain stable lamellipodia and front-to-back polarity during migration.

Cell migration relies on the polarized distribution and activation of both Rac1 and RhoA GTPases, with Rac1 being active at the leading edge, while RhoA is typically activated at the retracting edge to drive actomyosin fiber contractility (Chrzanowska-Wodnicka and Burridge, 1996; Schaks et al., 2019). Furthermore, cyclical and alternating activation of Rac1 and RhoA at the lamellipodia is also known to be required for lamellipodia extensions/retractions (ruffling). Here we show that ARHGAP29 depletion increases RhoA activation at the lamellipodia ruffles, consistent with observation that ARHGAP29 functions as RhoA GAP and is localized at the lamellipodia of migrating cells.

Interestingly, we also observed that ARHGAP29 depletion leads to perturbations in leading edge stress fiber populations (dorsal stress fibers and transverse arcs), hallmarked by an increase in nmMyoIIb which mediates contractility in these stress fibers (Hotulainen and Lappalainen, 2006). Contrary to ventral stress fibers, the roles and formation of dorsal stress fibers and transverse arc fibers remains poorly understood. Dorsal stress fibers polymerize from leading edge nascent focal adhesions (FAs). Functionally, they relay tension to nascent FAs, allowing for FA maturation, consequently defining cell polarity (Chrzanowska-Wodnicka and Burridge, 1996; Gandalovičová et al., 2016; Kocbiyik et al., 2026). However, dorsal stress fibers do not contain contractile actin. As such, dorsal stress fibers are attached and relay on contractility from transverse arcs to regulate nascent FA maturation and cell migration (Lee et al., 2018). In this study we observe that ARHGAP29 depletion leads to an increase in number and likely contractility of transverse arcs which would then affect FA maturation. Leading edge FA maturation and stability is important in the establishment and maintenance of front-to-back polarity (Gandalovičová et al., 2016; Kocbiyik et al., 2026). Thus, changes in transverse arcs result in defects in migration directionality

Transverse arc formation involves the end-to-end annealing of short actin bundles that have been cleaved and generated from the front of the lamellipodia. Annealing is largely a result of nmMyoII crosslinking of these actin bundles in an anti-parallel orientation, leading to a contractile actomyosin filament (Hotulainen and Lappalainen, 2006; Lee and Kumar, 2020). Further maturation of transverse arcs and fusing with FA-anchored dorsal stress fibers creates highly contractile ventral stress fibers (Hotulainen and Lappalainen, 2006). ARHGAP29 KD cells display increased transverse arcs which we propose result from improper maturation into ventral stress fibers. Three major mechanisms may be driving this ventral stress fiber maturation mechanism. First, increased transverse arc formation and contractility increase nascent FA maturation. High tension is known to stabilize FAs and an increase in stable and mature FAs leads to limited mobility (Beningo et al., 2001; Wolfenson et al., 2011; Stricker et al., 2013), thus an increase in RhoA-dependent activation of nmMyoII would lead to more contractile transverse arcs, increased FA maturation, and defects in re-orientation and maturing of transverse arcs into ventral stress fibers. Second, the formin homology 2 domain containing protein 1 (FHOD1) has been shown to increase transverse arc formation and be necessary for ventral stress fiber maturation (Schulze et al., 2014). FHOD1 is activated downstream of RhoA signaling (Takeya et al., 2008), thus increased RhoA signaling would increase FHOD1 activity, increasing the formation of transverse arcs. Thirdly, cofilin severing and remodeling of actin structures is necessary for transverse arc assembly and maturation (Lee and Kumar, 2020). RhoA-dependent signaling deactivates cofilin (Sumi et al., 1999). Thus, increased RhoA activity in ARHGAP29 KD cells might inhibit cofilin and prevent proper transverse arc maturation in ARHGAP29 KD cells. These three possibilities are not mutually exclusive and it is likely that all three of these mechanisms contribute to the transverse arc phenotype observed in ARHGAP29 KD cells. Understanding how ARHGAP29 regulates these mechanisms presents itself as an important area of study for future work identifying the role of ARHGAP29 in regulating actin polarity.

Increased ARHGAP29 expression has been associated with metastasis in a variety of cancer types (Qiao et al., 2017; Kolb et al., 2020; Shimizu et al., 2020; Hu et al., 2023; Jiang et al., 2023a; Kansy et al., 2024; Li et al., 2024; Cheng et al., 2025; Sun et al., 2025; Yang et al., 2025; Tröster et al., 2026). Our work shows that this change in ARHGAP29 expression likely changes contractility of stress fibers at the leading edge of metastasizing cancer cells. As a result, cells might have hyperactive lamellipodia, promoting migration. Additionally, mutations in ARHGAP29 have been largely implicated as the cause of non-syndromic cleft palate (Leslie et al., 2012; Liu et al., 2017; Paul et al., 2017; Adelizzi et al., 2026). Recent work has shown that ARHGAP29 regulates cell morphology of superficial layers of epithelial cells in palate shelves during palate fusing, allowing for successful palatogenesis (Adelizzi et al., 2026). Notably, ARHGAP29 regulation of cell morphology in the palate epithelium was as a result of increased contractility across the cell cortex that prevents palate fusion (Adelizzi et al., 2026). While our study focuses on mesenchymal cell migration, our identification of ARHGAP29 as a regulator of contractility at the lamellipodia of migrating cells aligns with the role of ARHGAP29 in regulating contractility in the palate epithelium. This shows a conserved function of ARHGAP29 in control of actomyosin contractility across cell lines. Furthermore, it remains interesting to speculate about how ARHGAP29 contributes to general organism development. Understanding the role of ARHGAP29 during development might reveal insight into cleft palate, other developmental disorders, and new contractility-based mechanisms during organism development and tissue fusion.

### Cross-talk between Rap2 and ARHGAP29 to regulate cell migration

Here, we propose that Rap2 works through ARHGAP29 to inhibit RhoA at the lamellipodia during cell migration. However, while similarities such as decreased migration, a loss of front-to-back polarity, and increased lamellipodia RhoA activity are present in both Rap2 KO cells (Neumann et al., 2025) and ARHGAP29 KD/KO cells, there are a variety of divergent phenotypes across these cell lines as well. Additionally, Rap2 KO leads to more severe defects in cell migration (Duncan et al., 2022; Neumann et al., 2025) as compared to ARHGAP29 KO. This indicates that while Rap2 and ARHGAP29 work together to inhibit RhoA at the lamellipodia, they likely function in other, non-overlapping cellular pathways as well.

Rap2 is a small monomeric GTPase. Small monomeric GTPases are known for interacting with a variety of effector proteins to regulate cellular processes (Bourne et al., 1990). Rap2 has been shown to be involved with other effectors, in addition to ARHGAP29, that promote cell migration. Specifically, Rap2 activation has been tied to binding β-arrestin. β-arrestin is involved in promoting cell ruffling and leading edge formation (Min and DeFea, 2011; Gera et al., 2017). Additionally, Rap2 has been shown to activate FAs and play a role in integrin recycling (Kinashi and Katagiri, 2005; Miertzschke et al., 2007). Rap2 KO cells have dramatic morphological phenotypes hallmarked by loss of leading edges and an increase in contractile ventral stress fibers (Neumann et al., 2025). These phenotypes are associated with increased RhoA signaling. However, they might also result from changes in activity of other effectors. Since Rap2 effectors have not been systematically studied, further work will be needed to elucidate further mechanisms by which Rap2 regulates lamellipodia ruffling and explain Rap2 KO cell phenotypes.

While Rap2 can interact with other migration related effectors, as a multi-domain protein containing large sections of IDR, ARHGAP29 also presents itself as a candidate for interacting with other migratory related proteins. ARHGAP29 interaction with other proteins has remained minimally studied. Other F-Bar domain containing proteins have been shown to function as scaffolds, recruiting actin regulatory proteins to specific membrane localizations. For example, Nervous Wreck (Nwk), a *D. melanogaster* F-Bar containing protein is capable of binding WASP once bound to the membrane. As a result, Nwk promotes membrane linked polymerization of branched actin network (Becalska Agata et al., 2013; Kelley et al., 2015). Other F-Bar domain containing proteins, such as the *S. pombe* protein Cdc15 function to localize specifically to the contractile ring. Here, Cdc15 regulates the contractile ring by scaffolding other cytokinetic proteins to the ring region (Snider et al., 2020). We propose that in addition to serving as RhoA GAP, ARHGAP29 might functions as a scaffolding factor potentially regulating the localization or activation of other migration regulatory proteins. Finally, ARHGAP29 contains large regions of IDR with no currently known function. Organization of IDR might create new binding surfaces for ARHGAP29 interaction with other migration related proteins. Thus, outside of function as a RhoA GAP, ARHGAP29 has the potential to serve as a scaffold and further promote actin dynamics and cell migration. Further identification of ARHGAP29 interacting proteins will help to identify the role of ARHGAP29 as a scaffold and help explain differences between ARHGAP29 KD cells and Rap2 KO cells.

### Rap2 regulation of ARHGAP29 oligomerization and activity

Our current data suggests that ARHGAP29 functions as a RhoA GAP in its oligomeric state. F-Bar domains have been found to be autoinhibitory of other Rho GAPs such as ARHGAP45 (de Kreuk et al., 2013). As such, F-Bar domains are generally believed to bind membranes in order to remove their autoinhibitory function, thus regulating specific functions to distinct membrane regions (Fig. 9A, steps 1-3). Thus, localization and dimerization/oligomerization of ARHGAP29 at the lamellipodia plasma membrane likely activate ARHGAP29, allowing it to function as a Rho GAP.

**Figure 9:**
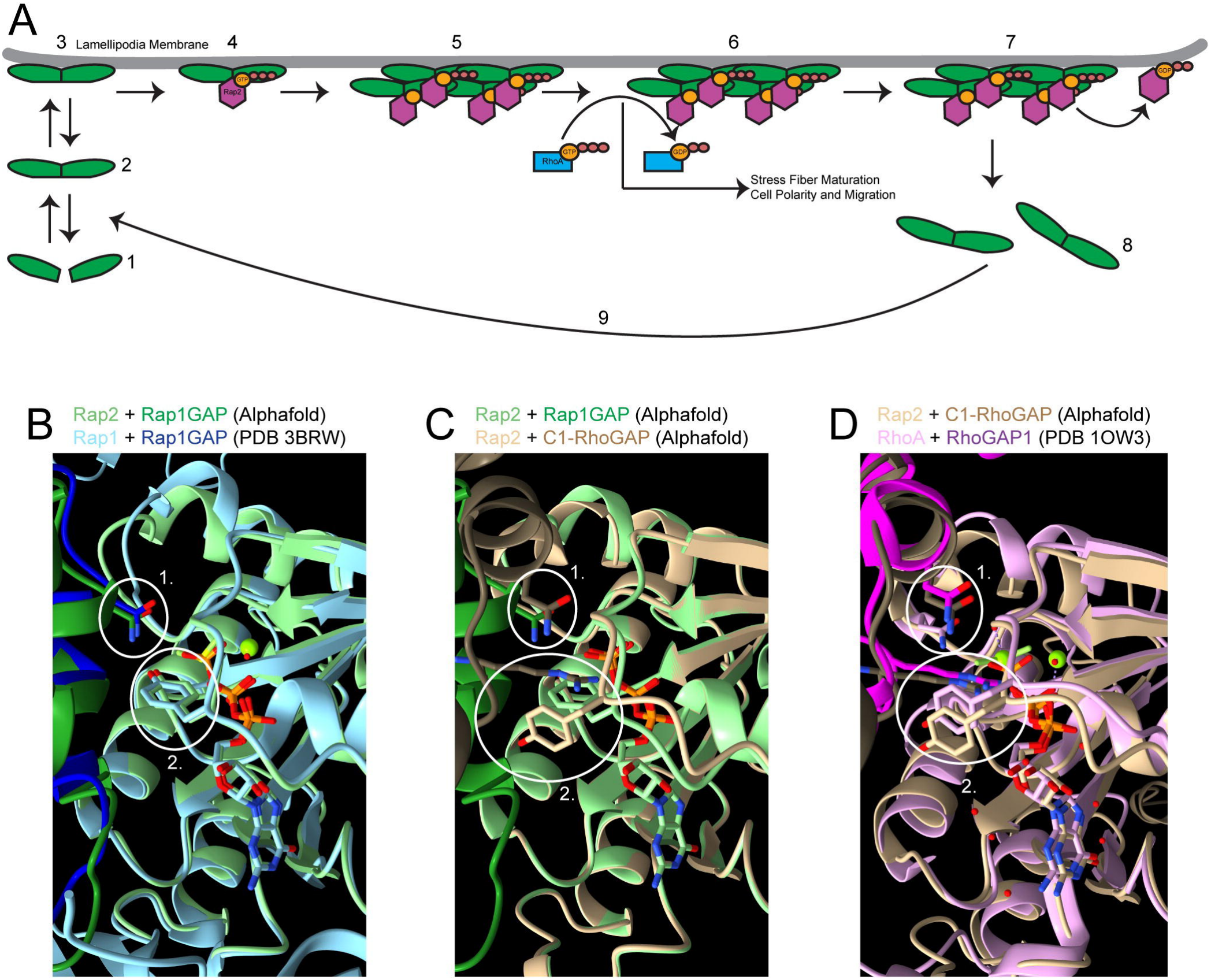
Model of ARHGAP29 function and regulation at the lamellipodia membrane. **(A)** Model showing ARHGAP29 oligomerization and function. (1-2) ARHGAP29 assembles into a dimer in the cytoplasm. (3) an ARHGAP29 dimer localizes to the lamellipodia membrane. (4) Active Rap2 binds to membrane localized ARGHAP29 dimers. (5) Rap2 binding stimulates ARHGAP29 oligomerization. (6) ARHGAP29 oligomers function as a GAP for RhoA. RhoA inactivation is necessary for proper leading edge stress fiber formation and maturation, resulting in proper cell polarity and migration. (7) ARHGAP29 oligomers cause Rap2 GTP hydrolysis, resulting in Rap2 dissociation from ARHGAP29. (8) Loss of Rap2 binding results in ARHGAP29 oligomers breaking apart and dissociating from the membrane. (9) ARHGAP29 dimers are released in the cytoplasm and might be trafficked to the membrane again. **(B-D)** Modeling of Rap2 ARHGAP29 RhoGAP versus RapGAP interaction. Overlay of solved structure of Rap1 binding Rap1GAP (PDB 3BRW) (Scrima et al., 2008) and AlphaFold-3 prediction of Rap2 binding Rap1GAP **(B).** 1. Asparagine thumbs of Rap1GAP. 2. Rap1 and Rap2 tyrosine residues angled inward towards the GTP. Overlay of AlphaFold-3 prediction of Rap2 binding Rap1GAP and AlphaFold-3 prediction of Rap2 binding the ARHGAP29 C1-RhoGAP domain **(C).** 1. Asparagine thumb of Rap1GAP and similarly localized Asparagine residue from the ARHGAP29 RhoGAP domain. 2. Rap2 tyrosine angled away from GTP allowing arginine finger of the ARHGAP29 RhoGAP domain to interact with GTP. When bound to Rap1GAP, this tyrosine is angled inward and would interfere with arginine finger interactions. Overaly of AlphaFold-3 prediction of Rap2 binding the ARHGAP29 C1-RhoGAP domain and solved structure of RhoA binding RhoGAP1 (PDB 1OW3) (Graham et al., 2002) **(D).** 1. Catalytic glutamine of RhoA positioned to interact with GTP and asparagine of ARHGAP29 RhoGAP domain and RhoGAP1 in a similar position. 2. Arginine finger of ARHGAP29 RhoGAP domain and RhoGAP1 interacting with GTP. Tyrosine residues are turned to face away from GTP to allow for arginine finger interaction.

Interestingly, our work suggests that plasma membrane localization of ARHGAP29 may not be sufficient to drive ARHGAP29 RhoA GAP function. Instead, we show that Rap2 binding to the ARHGAP29 dimer promotes ARHGAP29 association into larger structures that are likely ARHGAP29 oligomers (Fig. 9A, steps 4-5). As Rap2 KO cells (Neumann et al., 2025) and ARHGAP29 KO cells both are hallmarked by increased RhoA activity, we conclude that Rap2 promotion of ARHGAP29 oligomers helps drive ARHGAP29 Rho GAP activity (Fig. 9, step 6). However, the mechanisms that drive this process remain unclear. As oligomers, F-Bar domain containing proteins can associate both laterally and tip-to-tip (McDonald et al., 2015; McDonald et al., 2016; Snider et al., 2021). We show that Rap2 associates with the ARHGAP29 dimer at the RhoGAP domain. Thus, this association must provide favorable conditions for electrostatic lateral or tip-to-tip ARHGAP29 interactions. This could be accomplished through Rap2 stabilization of the ARHGAP29 dimer itself, allowing it time to form oligomers. Additionally, ARHGAP29 has large regions of IDR. IDR might affect ARHGAP29 domain organization, potentially leaving regions between domains unorganized and structurally located to inhibit the formation of a larger ARHGAP29 structure. Since protein binding can structure IDRs (Morris et al., 2021), Rap2 binding ARHGAP29 might result in an altered ARHGAP29 protein structure that is then not hindered from oligomerizing. More study into the ARHGAP29-Rap2 interaction might answer these questions and provide a biochemical justification for how Rap2 promotes ARHGAP29 oligomerization.

Regardless of the specific mechanism, the need for Rap2 to allow for ARHGAP29 oligomerization for its function adds an interesting layer of regulation to RhoA activity. Based on our proposed mechanism, Rap2 likely needs to be present at the lamellipodia to allow for RhoA inactivation through ARHGAP29 (Fig. 9A, step 4-6). We have previously shown that Rap2 membrane localization is highly regulated. First, Rap2 is be tri-mono-ubiquitylated by Rab40/Cullin5 complex. This allows for Rap2 activation, which in turn promotes its lamellipodia localization (Duncan et al., 2022; Neumann et al., 2025). Since we show that GTP bound Rap2 binds ARHGAP29, Rap2 ubiquitylation must occur prior to its ARHGAP29 binding. As such, regulation of Rap2 provides a tight layer of regulation on ARHGAP29 dependent RhoA inactivation. In a tightly regulated process, such as cell migration, having multiple checks and balances allows for precise spatiotemporal regulation of major signaling events. Thus, the Rap2 interaction with ARHGAP29 serves as a fascinating multi-step mechanism for regulation of Rho GTPases during cell migration for further study.

As a promoter of ARHGAP29 oligomerization, it is interesting to speculate as to how Rap2 regulation of ARHGAP29 oligomers might change ARHGAP29 functions outside of its RhoA GAP activity. On the membrane, oligomerization of F-Bar proteins is often associated with membrane tubulation (Frost et al., 2008; McDonald et al., 2016). While we did not investigate ARHGAP29-induced membrane tubulation in this study, it is interesting to speculate that ARHGAP29 oligomerization might function to help deform the plasma membrane during lamellipodia ruffling. As a result, Rap2 promotion of ARHGAP29 oligomers could help contribute to the dynamic ruffling of the lamellipodia. Future work using liposomes and recombinant protein could work to address the potential role of ARHGAP29 oligomers in membrane tubulation. However, other F-Bar domain containing proteins have been observed to not cause membrane tubulation. Instead, these proteins largely function as scaffolds, recruiting and activating proteins at specific membrane localizations (McDonald et al., 2015; Snider et al., 2020). Since ARHGAP29 is a large multidomain protein, it is reasonable to assume it might function as a scaffold for other migratory related proteins. As such, the interaction of Rap2 with ARHGAP29 could regulate a large variety of processes involving other proteins. Future work identifying new functions of ARHGAP29 should account for the ARHGAP29 oligomerization promoting role of Rap2.

### ARHGAP29 is a Rap GAP

Surprisingly, our data suggest that ARHGAP29 may also function as a Rap2 GAP (Fig. 9A step 7). As Rho GTPases and Rap GTPases have different GAP interactions that drive GTP hydrolysis, previous cross reactivity between Rho and Rap GAPs has not been recorded. Rho GTPases have a catalytic glutamine residue that is necessary for GTP hydrolysis. Rho GAPs extend an arginine residue (known as the arginine finger) into the Rho GTP binding pocket. Arginine fingers serve to neutralize negative charges and stabilize the position of the catalytic glutamine residue, allowing for GTP hydrolysis (Rittinger et al., 1997; Graham et al., 2002). Rap GTPases do not have a catalytic glutamine but instead use their glutamine residue to facilitate interactions with Rap GAPs. Rap GAPs insert an asparagine residue (known as the asparagine thumb) into the GTP pocket of Rap GTPases. The asparagine thumb mimics the catalytic glutamine in Rho GTPases, allowing for GTP hydrolysis (Brinkmann et al., 2002; Scrima et al., 2008). Notably, arginine fingers are considered unable to insert into Rap GTP binding pockets as Rap GTPases contain a tyrosine residue which is believed to sterically hinder the arginine finger from making contact with the GTP molecule. This tyrosine residue in Rho GTPases is turned outward, allowing for arginine finger interaction with GTP (Rittinger et al., 1997; Brinkmann et al., 2002; Scrima et al., 2008). To confirm Rap2 interactions with GAPs in this manner, we used AlphaFold-3 to predict Rap2 interactions with Rap1GAP. In this model, Rap2 is structurally similar to the solved structure of Rap1 interacting with Rap1GAP, where Rap1GAP has an asparagine thumb near the GTPase GTP binding pocket. Additionally, the tyrosine residue of Rap2 is angled inwards towards the GTP molecule, just like that of Rap1 (Fig. 9B). This raises a question of how ARHGAP29 can function as a Rap2 GAP. Interestingly, AlphaFold-3 modeling of Rap2 interacting with the ARHGAP29 RhoGAP domain predicts that the Rap2 tyrosine residue is angled away from the GTP molecule, allowing for the ARHAP29 arginine finger to interact with GTP. Furthermore, the ARHGAP29 RhoGAP domain contains an asparagine residue which is predicted to align closely to the Rap1GAP asparagine thumb, suggesting that ARHGAP29 might contain a non-canonical asparagine thumb (Fig. 9C). Additionally, overlaying the AlphaFold-3 Rap2 ARHGAP29 C1-RhoGAP model with a previously solved structure of RhoA interacting with the RhoGAP1 predicts that the arginine finger of ARHGAP29 interacts with Rap2 like the arginine finger of RhoGAP1 interacts with RhoA. Finally, the catalytic glutamine residue of RhoA is similarly localized to the abnormal asparagine of the ARHGAP29 RhoGAP domain, further suggesting that this asparagine might function as a noncanonical asparagine thumb. Interestingly, RhoGAP1 contains an asparagine in a similar position, suggesting a conserved function of this residue across Rho GAP proteins (Fig. 9D). We show that the ARHGAP29 RhoGAP domain arginine finger mutant (R707A) displays increased binding to RhoA, suggesting that residue 707 is the arginine finger for ARHGAP29. As Rap2 was not observed have the same increase in binding to the arginine finger mutant as RhoA, we conclude that the ARHGAP29 arginine finger is less important for GAP activity of Rap2 as compared with RhoA. Thus, our data and this modeling suggest a unique interaction. The potential presence of a noncanonical asparagine thumb might drive the GAP interaction between the Rap2 GTPase and ARHGAP29, a RhoGAP. It is important to note that function of this noncanonical asparagine finger is based entirely on *in silico* modeling. Thus, further studies will be needed to directly test this hypothesis.

Additionally, we propose that ARHGAP29 is a Rap2 effector while also functioning as a Rap2 GAP. While a GTPase effector also functioning as the same GTPases GAP is uncommon, it is not novel. Arf GTPases are known to have effectors which also function as Arf GAPs. ASAP1 is a known Arf GAP with a variety of effector functions. ASAP1 functions in cell migration by localizing to focal adhesions and directly binding nmMyoIIa (Randazzo et al., 2000; Chen et al., 2016). Additionally, ASAP1 functions with Rab11 to regulate endocytic recycling (Inoue et al., 2008). Notably, in these functions, ASAP1 does not function as an Arf GAP. Instead, nmMyoIIa binding and the ASAP1 PH domain binding phosphoinositides simulates Arf GTP hydrolysis (Soubias et al., 2025). This shows an established mechanism of a GAP having effector function that stimulates GTP hydrolysis, allowing for a delay between GTPase binding and GAP activity. A similar mechanism might exist with Rap2 and ARHGAP29. As Rap2 promotes ARHGAP29 oligomerization and RhoA hydrolysis, ARHGAP29 might require self-interaction and RhoA interaction to stimulate Rap2 GTP hydrolysis. Understanding how these interactions regulate ARHGAP29 Rap GAP activity will be key to understanding the regulation of ARHGAP29 as a Rap2 GAP and Rap2 effector.

We show that the RhoGAP domain of ARHGAP29 can function as a GAP not only for RhoA, but also for Rap2. The duality of this GAP activity can also contribute to the difference in phenotype of ARHGAP29 KD and Rap2 KO cells. Increased RhoA activity is often associated with a loss of cell polarity, a phenotype observed in ARHGAP29 KD cells. However, Rap2 promotes lamellipodia ruffling (Neumann et al., 2025). Increased Rap2 activity would then promote branched actin polymerization. This phenotype is also associated with ARHGAP29 KD cells as these cells, while having minimal polarity, display large regions of actin ruffling across the cell. This ARHGAP29 regulation of both RhoA and Rap2 then further works to explain the differences between ARHGAP29 KD and Rap2 KO cells. Additionally, this duality of RhoA and Rap2 regulation by ARHGAP29 further promotes the role of ARHGAP29 as a promoter of cell migration and polarity.

### Study limitations

In this study, we use a variety of techniques to show that ARHGAP29 regulates leading edge stress fiber populations. Additionally, we show how Rap2 can bind and regulate ARHGAP29 oligomerization and GAP activity. However, we were unable to do major experiments involving ARHGAP29 overexpression or full-length recombinant proteins since ARHGAP29 overexpression in MDA-MB-231 had an impact on many cell functions, including cell migration, presumably by inactivating RhoA. This did not allow us to investigate ARHGAP29 dynamics in relation to its leading edge function. Additionally, it provided restriction into investigating mechanisms regulating ARHGAP29 localization. Furthermore, we were unable to do large scale GAP assays or more detailed recombinant protein-binding assays involving FL-ARHGAP29. Use of baculovirus was attempted to express and purify recombinant ARHGAP29 from insect cells. However, generation and purification of large amounts of recombinant ARHGAP29 has proven technically challenging. Instead, the ARHGAP29 C1-RhoGAP domain was used for GAP assays, thus, we may have missed some of the aspects regulating GAP function due to lack of other ARHGAP29 domains, as well as absence of the membranes.

## MATERIALS AND METHODS

### Cell culture

MDA-MB-231 cells were cultured in 231 media (DMEM with 4.5 g/liter glucose, 5.84 g/liter L-glutamine, 1% sodium pyruvate, 1% nonessential amino acids, 1 µg/ml insulin, 1% penicillin/streptomycin, and 10% FBS). HEK293FT cells were cultured in 293T media (DMEM with 4.5 g/liter glucose, 5.84 g/liter L-glutamine, 1% penicillin/streptomycin, and 10% FBS). All MDA-MB-231 stable cells lines used in this study were generated using lentivirus plasmid pLVX as previously described (Neumann et al., 2025). Cell lines were routinely tested for mycoplasma. Additionally, all cell lines were authenticated in accordance with ATCC standards.

### Generation of ARHGAP29 KO cell lines

MDA-MB-231 cells stably expressing Tet-inducible Cas9 were created using lentivirus. Cells were grown in a 12-well dish to ∼75% confluency. Cells were then treated with 1 µg/ml doxycycline for 24 h to induce Cas9 expression. After 24 h, cells were cotransfected with crRNA:tracrRNA mix (2 different crRNAs, exon 11 and exon 14 targets) and DharmaFECT Duo transfection reagent as described by the Horizon Discovery DharmaFECT Duo protocol available online. Transfected cells were incubated for 24 h, trypsinized, and plated for single clones. Clones were screened through western blotting, then genotyping PCR and Sanger. gRNAs were purchased from Horizon Discovery (Edit-R Predesigned synthetic crRNA), as well as synthetic tracrRNA.

ARHGAP29 Exon 11 target sequence: CTCCTCTTCTGCACGAAACA

ARHGAP29 Exon 14 target sequence: TCTAACAGTGCAGATATAAC

### Generation of dox-inducible ARHGAP29 shRNA KD cell lines

Lentivirus was used to create MDA-MB-231 cells stably expressing Tet-inducible ARHGAP29 shRNA targeting exon 3 (Lentivirus plasmid obtained from VectorBuilder). Cells were selected with blasticidin (5 µg/mL). To induce ARHGAP29 knockdown, cells with 1 µg/ml doxycycline for 72 hours. ARHGAP29 knockdown was confirmed via western blot.

ARHGAP29 shRNA#3 sequence: GCCTCACTGGAATTATCTTTACTCGAGTAAAG ATAATTCCAGTGAGGC

### Cell lysis and Western blotting

Unless otherwise stated, cells were lysed on ice in buffer containing 20 mM Hepes, pH 7.4, 150 mM NaCl, 1% Triton X-100, and 1 mM PMSF. After 30 min, lysates were clarified at 15,000 *g* in a prechilled microcentrifuge. Supernatants were collected and analyzed via Bradford assay.

Lysate samples were prepared in 5X-SDS loading dye, boiled for 5 min at 95°C, and separated via SDS-PAGE. Gels were transferred onto 0.45-µm polyvinylidene difluoride membrane, followed by blocking for 1 hour in Intercept Blocking Buffer diluted in Tris buffered Saline + 0.05% tween (TBST) 1:3. Primary antibodies (made in diluted Intercept Blocking Buffer) were incubated overnight at 4°C. Blots were then washed in TBST (Tris-buffered saline + 0.05% TWEEN) followed by incubation with IRDye fluorescent secondary antibody (diluted Intercept Blocking Buffer) for 1 hour at room temperature. Blots were washed again with TBST before final imaging on a Li-Cor Odyssey CLx.

### Random migration assay

A single-cell migration assay was performed using live-cell imaging. Imaging was conducted on an OLYMPUS IX83 inverted confocal microscope with a temperature-controlled stage top, which was maintained at 37°C with 5% CO_2_. Cells were plated uniformly in a 35 mm glass-bottom Petri dish that was pre-coated with Fibronectin. Fibronectin coating was performed by allowing the Fibronectin solution to dry for 1 hour under UV light. Cells were then seeded and allowed to adhere overnight. The next day, the old culture medium was replaced with a fresh medium the next day before starting the live imaging experiment. The time-lapse imaging was automatically taken and set to take at 20-minute intervals, capturing a total of 36 frames, resulting in a 12-hour time-lapse movie.

### Live imaging of actin ruffling

Live dynamics of actin were observed in control and ARHGAP29 KD cells using SPY555-FastAct. Briefly, cells were treated with doxycycline for 48 hours. Cells were then seeded in collogen coated glass bottom dishes and treated with doxycycline for another 24 hours. After 72 hours of total doxycycline treatment, SPY555-FastAct was added to cells at a 1:1000 dilution for 2 hours prior to imaging. Cells were imaged on a spinning disc confocal microscope with environmental control chamber. Z-projections were taken at a range of 5 µm with a 1 µm step.

Images were taken every 2 mins for 1 hour.

### Immunofluorescence staining

MDA-MB-231 cells were seeded onto 1X collagen-coated glass cover glass slips and grown in full growth media for approximately 24 hours. Cells were later washed with room temperature PBS (TBS in case of phospho-antibody staining) and fixed it with 4% Paraformaldehyde for 15 minutes at RT. Cells were then quenched for 5 minutes with Quench buffer (375 mg of glycine diluted in PBS), and incubated in Incubation buffer (1ml of FBS, PBS, 1% BSA, 200mg saponin) for 30 minutes. Acti-stain 555 (phalloidin) was diluted at 1:100 and incubated with cells for 30 minutes in a humidified chamber. Cells were treated with 1:1600-1:2000 Hoechst stain for 5 minutes, then washed twice with PBS. Coverslips were then mounted onto glass slides using Vectashield.

### Purification of recombinant protein from *E. coli*

pGex6p-1 was used to express GST tagged proteins in BL21-GOLD competent cells. Briefly, 100 mL cultures were grown overnight at 37°C. Cultures were diluted in 1L of terrific broth and grown briefly at 37°C until they reached an OD of approximately 0.6. Protein expression was induced in cultures by adding IPTG to 0.25 mM and shaking overnight at 16°C. Cultures were pelleted and resuspended in 20 mL lysis buffer (20 mM Hepes, pH 7.4, 150 mM NaCl, 0.1% Tween, 1 mM PMSF, 1 mM MgCl_2_, and 1 mM 2-mercaptoethanol). Cells were then lysed vie French Press. Lysate was clarified via centrifugation. 2 mL of 50% Glutathione beads slurry in reaction buffer (20 mM HEPES pH 7.4, 150 mM NaCl) was added to clarified lysate and incubated while rotating at 4°C for 1 hour. Beads were washed 3x with wash buffer (20 mM Hepes, pH 7.4, 600 mM NaCl, 0.1% Tween, and 1 mM MgCl_2_).

For GST fusion proteins, beads were then washed with reaction buffer. To elute, beads were resuspended in 1 mL 25 mM Glutathione made in reaction buffer and rotated for 30 mins. Supernatant was collected and elution was repeated. Supernatant was dialyzed 2x in 2L of reaction buffer (containing 1 mM MgCl_2_ if the protein was a GTPase), stirring at 4°C for a minimum of 3 hours. Purity of eluted protein was analyzed via SDS-PAGE and Coomassie staining. Protein concentration was measured using a Bradford assay.

For proteins cleaved from GST, after washing with wash buffer, beads were washed 3x with cleavage buffer (20 mM Hepes, pH 7.4, 150 mM NaCl, 0.1% Tween, and 1 mM EDTA). Cleavage from GST was performed by resuspending beads in 1 mL cleavage buffer and approximately 5-10 µg of HRC-3V protease. Cleavage was performed at 4°C overnight while rotating. Supernatant was collected and beads were washed with 1 mL of cleavage buffer. Supernatant was collected and pooled. PMSF was added to 1 mM and chymostatin was added to 0.2 mM. Purity of eluted protein was analyzed via SDS-PAGE and Coomassie staining. Protein concentration was measured using a Bradford assay.

### GAP assay

GAP assays were performed using the Cytoskeleton Enzyme Linked Inorganic Phosphate Assay (ELIPA) kit. Briefly, 55 µg of GST-GTPases were locked with 10 mM EDTA and 200 µM GTP in reaction buffer (20 mM Hepes, pH 7.4, 150 mM NaCl) and rotated at room temperature for 20 mins. GST-GTPase concentration during locking was 1mg/mL. A reaction mixture was made containing 1.5 µL ELIPA reagent 2 and 30 µL ELIPA reagent 1. Reaction mixture, 50 µg locked GST-GTPase, and 20 µg ARHGAP29 C1-RhoGAP domain (or volumetric equivalent of reaction buffer) were combined and brought to 127.35 µL for RhoA GAP assays, and 150 µL for Rap2 GAP assays with reaction buffer. Mixture was pipetted into a half volume 96 well plate and placed on ice for 5 mins. 15 mM chilled MgCl_2_ was added to start the reaction (brining the reaction to 150µL) and the plate was immediately added into a Biotek Cytation 3 plate reader. Absorbance was read at 360 nm every 15 seconds for 30 mins at room temperature. The start of reported data was determined from where the GST-GTPase and ARHGAP29 C1-RhoGAP domain condition began to have a positive slope of absorbance at 360 nm.

### Recombinant GST-GTPase and ARHGAP29 C1-RhoGAP binding assay

GST-GTPases were locked with locked with GDP or a non-hydrolysable GTP analog (GMPPCP, PMPPNP, GTP s depending on availability). 5 µg GST-GTPases were mixed with 15 mM EDTA, 5 mM GDP/GTP analog and reaction buffer (20 mM Hepes, pH 7.4, 150 mM NaCl) to make a 100 µL reaction. After rotating for 20 mins 40 mM MgCl_2_ was added to the reaction and the reaction rotated for another 10 mins to complete locking. 45 µL of 50% Glutathione bead slurry was added to locked GTPase and rotated for 30 mins. Beads were washed 3x with 1 mL reaction buffer containing 1mM MgCl_2_. All supernatant was removed from beads and beads were resuspended in 200 µL of reaction buffer containing 1mM MgCl_2_. To start the binding, 10 µg ARHGAP29 C1-RhoGAP domain was added and the reaction was rotated for 30 mins. Then, beads were washed 3x with 1 mL wash buffer (20 mM Hepes, pH 7.4, 600 mM NaCl, .1% triton, 1mM MgCl_2_). All wash buffer was removed from beads, and protein was eluted by boiling beads in 35 µL 1x SDS sample buffer for 10 mins. 10 µL of elution was loaded on an SDS-PAGE gel and the presence of C1-RhoGAP domain and GST-GTPases was observed with Coomassie staining.

### Transient transfection

Transient transfections of MDA-MB-231 cells were carried out using the X-tremeGENE transfection reagent following the manufacturer’s recommended protocol. For the transfection with the RhoA biosensor (dTom-2xrGBD), cells were plated in a 35mm collagen coated glass-bottom dish and transfection was performed the next day. Time lapse imaging was performed the day after transfection. Transient transfection of HEK293FT was performed using calcium phosphate.

### AlphaFold-3 modeling

AlphaFold server was used for all modeling. Protein sequences were uploaded from UniProt and GTP was selected as a ligand for GTPases. All AlphaFold predicted models were observed and the most confident model was used for analysis. PAE plots and IPTMs values of models were reported. Visualization and analysis of models was performed in ChimeraX. Hydrogen bonds were defined using the H-bonds tool (maximum bond length 0.095Å, intramodel, limited by across chain). Contacts were defined using the contacts tool (VWD overlap >-0.39Å, intramodel, limited by across chain).

### GFP-ARHGAP29 binding assays from lysate

GFP-ARHGAP29 constructs were transfected into HEK 293FT cells using calcium phosphate. The next day, cells were lysed in reaction buffer (20 mM Hepes, pH 7.4, 150 mM NaCl) containing 1% triton and 1mM PMSF and lysed on ice for 10 mins. Lysate was clarified by centrifugation and lysate protein concentration was assessed using a Bradford assay. 5 µg of lysate was set aside as an input to control for GFP-ARHGAP29 construct expression.

GST-GTPases were locked with GDP or a non-hydrolysable GTP analog (GMPPCP, PMPPNP, GTP s depending on availability). Briefly, 20 µg GST-GTPase was mixed with 15 mM EDTA, 5 mM GDP/GTP analog and reaction buffer to a volume of 100 µL. After rotating for 20 mins, 40 mM MgCl_2_ was added and the reaction rotated for 10 minutes to finish locking. For reactions combining GST-GTPase and a cleaved GTPase, proteins were combined in 1 tube for locking.

1 mg of lysate was added to locked GST-GTPase mixture and brought to 500 µL with reaction buffer (note: reaction buffer was added first to dilute the MgCl_2_ prior to lysate addition). Reaction rotated for 30 mins. Then, 45µL of 50% Glutathione bead slurry was added and the reaction rotated for another 30 mins. Beads were washed 5x with wash buffer (20 mM HEPES pH 7.4, 300 mM NaCl, 0.1% triton, 1 mM MgCl_2_). All buffer was removed from beads and protein was eluted by boiling beads with 35 µL of 1x SDS sample buffer for 10 mins. 20 µL of sample was run for western blot analysis of GFP-ARHGAP29 binding. 10 µL of sample was used for Coomassie staining to validate of GST-GTPase loading

### Sucrose gradient assays

Sucrose gradients were constructed with sucrose diluted in reaction buffer. Gradients were layered from bottom to top with 100 µL of the following chilled sucrose solution concentrations: 2 M, 1.85 M, 1.7 M, 1.55 M, 1.4 M, 1.25 M, 1.1 M, 0.95 M, 0.8 M, 0.65 M, 0.5 M. 250 µL cell lysate was added on top of the completed gradient.

For gradients using ARHGAP29 overexpression constructs, HA-GFP-ARHGAP29 constructs were transfected into HEK 293FT cells using calcium phosphate. The next day, cells were lysed in reaction buffer (20 mM Hepes, pH 7.4, 150 mM NaCl) containing 1% triton and 1mM PMSF and lysed on ice for 10 mins. Lysate was clarified by centrifugation. For gradients using endogenous ARHGAP29, cells were lysed in the same manner, but only 920 µg at a volume of 250 µL lysate was added. For conditions where SDS was added, after lysate clarification, 1% SDS and 5 mM EDTA were added. Lysate was then placed at 42°C for 5 mins. Lysate was then loaded onto the sucrose gradient. Gradients were spun at 135,000 xg at 4°C for 16 hours in an ultracentrifuge. Immediately after spinning, 150 µL was removed from the gradient. Then, fractions were collected in 100 µL aliquots. Aliquots were boiled with 25 µL 1x SDS sample dye and 20 µL of each aliquot was run on a gel for western blot analysis.

### Purified GFP-ARHGAP29 binding assays with RhoA and Rap2a

GFP-Nanobody Affigel was created by combining 0.5 mL Affigel10 and 0.5 mL Affigel15. Affigel was washed 3x with water. Washed Affigel was resuspended in reaction buffer (20 mM Hepes, pH 7.4, 150 mM NaCl) and 1 mg of GST-GFP-Nanobody was added. Protein and Affigel incubated overnight while rotating at 4°C. Affigel was washed 2x with bead buffer (50 mM Tris, pH 8.0, 100 mM NaCl) and then resuspended in 1 mL bead buffer and rotated at room temperature for 1 hour. Affigel was washed once more in bead buffer and then once in reaction buffer. Affigel was resuspended in reaction buffer to make a 50% slurry. Slurry was stored at 4°C.

HEK 293FT cells were transfected with GFP or GFP-ARHGAP29 constructs with calcium phosphate. 2 plates were transfected for every three reaction conditions. The next day, plates were washed 1x with reaction buffer and scraped into 1 mL lysis buffer (20 mM Hepes, pH 7.4, 150 mM NaCl, 1% triton, 1 mM PMSF) and lysed on ice for 10 mins. Lysate was cleared by centrifugation. Clarified lysate was combined with 50 µL of 50% GFP-Nanobody Affigel slurry per reaction condition and rotated for 1 hour at room temperature. Affigel was washed 5x with wash buffer (20 mM Hepes, pH 7.4, 300 mM NaCl, 0.1% triton). Affigel was then washed 1x with reaction buffer and resuspended in reaction buffer.

Cleaved GTPases were locked with GDP or a non-hydrolysable GTP analog (GMPPCP, PMPPNP, GTP s depending on availability). Briefly, 2.5 µg GTPase was mixed with 15 mM EDTA, 5 mM GDP/GTP analog and reaction buffer to a volume of 100 µL. After rotating for 20 mins, 40 mM MgCl_2_ was added and the reaction rotated for 10 minutes to finish locking. For reactions combining multiples GTPase, proteins were combined in 1 tube for locking.

GFP-ARHGAP29 bound GFP-Nanobody Affigel was added to locked GTPase. 200 µM BSA was added to the reaction, and volume was brought to 500 µL with reaction buffer. Reaction was rotated for 30 mins at room temperature. Affigel was washed 5x with 500 salt wash buffer (20 mM Hepes, pH 7.4, 500 mM NaCl, 0.1% triton, 1mM MgCl_2_). Wash buffer was removed and Affigel was eluted by boiling in 50 µL 1x SDS sample buffer for 10 mins. 10 µL of elution was taken for western blot analysis and 20 µL was taken for Coomassie staining.

### Arginine finger mutant binding assays

20 µg of GST-C1-RhoGAP domain proteins were incubated with 50 µL of 50% GST bead slurry at a total volume of 250 µL in reaction buffer (20 mM Hepes, pH 7.4, 150 mM NaCl) for 30 minutes. Beads were washed once with 1 mL wash buffer (20 mM Hepes, pH 7.4, 600 mM NaCl, .1% triton, 1mM MgCl_2_) and once with 1 mL reaction buffer. before use of beads, all buffer was removed.

GTPases were locked with locked with a non-hydrolysable GTP analog (GMPPCP). 20 µg GST-GTPases were mixed with 15 mM EDTA, 5 mM GDP/GTP analog and reaction buffer (20 mM Hepes, pH 7.4, 150 mM NaCl) to make a 100 µL reaction. After rotating for 20 mins 40 mM MgCl_2_ was added to the reaction and the reaction rotated for another 10 mins to complete locking. Locked GTPases were evenly split into the GST-C1-RhoGAP beads and total volume was brought to 250 µL with reaction buffer. Beads and GTPases were rotated for 30 minutes. After rotating, beads were washed 5x with wash buffer. All buffer was removed from beads and protein was eluted by boiling beads with 35 µL of 1x SDS sample buffer for 10 mins. 5 µL of protein was used for western blotting to quantify the presence of GST-C1-RhoGAP and GTPases.

### Active Rap2 pulldown assays

GST-RalGDS was purified as previously described (Duncan et al., 2022). MDA-MB-231 cells stably expressing GFP-Rap2a were grown in 10cm plates to 90% confluency, then harvested and pelleted (frozen if necessary). Pellets were lysed in buffer containing 20 mM Hepes, pH 7.4, 150 mM NaCl, 1% Triton X-100, 1 mM PMSF, and 5 mM iodoacetamide (DUB inhibitor) on ice for 30 mins. Lysate was clarified in chilled microcentrifuge at 21,000xg. Lysate was brought to equal concentration and volume in buffer containing 20mM Hepes pH 7.4 and 150mM NaCl. 20 µg of either GST (control) or GST-RalGDS was added to the lysate. Lysate controls (equal µg across conditions) were also taken for later use. Tubes with the GST proteins and lysate mixture were rotated for 60 mins at room temperature. 45 µL of glutathione beads (50% in PBS) were added to the tubes, and rotation was continued for 30 more minutes. Beads were then washed 5x in 1 mL buffer containing 20 mM Hepes, pH 7.4, 300 mM NaCl, and 0.1% Triton X-100.

Protein was eluted from beads in 35 µL of 1x SDS sample loading dye, separated by SDS-PAGE and analyzed by Coomassie staining and western blot. 20 µL of elution and lysate controls were used for western blotting. 10 µL of elution was used for Coomassie staining to confirm the presence of GST-RalGDS.

### Image acquisition

All fixed cell imaging was performed on a widefield inverted Zeiss Axiovert 200M microscope using a 63X oil-objective, QE charge-coupled device camera (Sensicam), and Slidebook v. 6.0 software (Intelligent Imaging Innovations). Images were taken as z-stacks with 0.5 µm step intervals. All images were deconvolved (Nearest Neighbors) using the Intelligent Imaging Innovations software. Further image processing was performed in Fiji software.

All live imaging was performed on a spinning disk confocal inverted Zeiss AxioVert 200M microscope using a 63X oil-objective equipped with a Hammamatsu ORCA-FusionBT digital camera, intelligent imaging innovations laser stack with 488nm and 561nm lasers and Slidebook V 6.0 software (intelligent imaging innovations). Further image processing was performed in Fiji software.

### Statistical analysis

Graphs are displayed as biological replicates (opaque dots) overlayed on technical replicates (translucent dots). Error bars represent the standard deviation of the biological replicates.

Replicates are displayed by color. Statistical analysis was performed on biological replicates (when possible) which were calculated from the mean of the technical replicates. For all analyses comparing 3 or more conditions, a one-way ANOVA was used with comparisons run for each column against the mean of each other column. All significant p-values are displayed on graphs. For all analyses comparing 2 conditions, a Welch’s t-test was used with all significant p-values displayed.

### Image and Western Blot analysis

*<u>Random single-cell migration analysis</u>* (Fig. 1A-C) was performed using the Manual Tracking Excellence-Pro software. Cells were tracked by their geographic center. Only cells that remind in focus throughout the whole time-lapse series and did not divide were tracked. Data was generated, and parameters were acquired. Distance was defined as the total distance from a cell start location to end location, measured in a straight line. Length was defined as the distance of the total migratory path of the cell. Speed was defined as 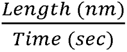 and directionality was defined as 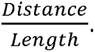

*<u>Cell morphology analysis</u>* (Fig. 1E-F, 1H-I) was performed using Fiji. Images were max projected to include all stacks in which the actin cytoskeleton or anti-α-actinin staining was in focus. The actin cytoskeleton or anti-α-actinin staining from the resulting projection was traced using the polygon selection tool to create an ROI of the cell perimeter. The area, fitted ellipse, and perimeter of the ROI was then measured. Area was defined as the area (µm^2^), circularity as 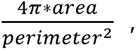, and aspect ratio as the 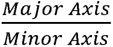 of the fitted ellipse of the ROI.

<u>GST-GTPase binding ARGHAP29 C1-RhoGAP analysis</u> (Fig. 2C, 4C-D) was performed in Fiji using the analyze gels tool. Area of C1-RhoGAP and GST-GTPase were obtained from the Coomassie stained gel and used to calculate C1-RhoGAP binding. Binding was defined as 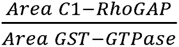 (Fig. 2C). For comparing multiple GTPases, the values were normalized, dividing each C1-RhoGAP binding value by the median GST-RhoA GTP C1-RhoGAP binding (Fig. 4C). GTP/GDP preference was calculated for each GST-GTPase for each replicate and was defined as 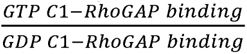 (Fig. 3D).

*<u>RhoA Biosensor ruffle enrichment</u>* (Fig. 2G-I) was measured by drawing a line through ruffles with the RhoA biosensor. Lines were drawn through three ruffles per cell. One at the start, middle, and end of each video. Ruffles were only selected if they were distinct from adjacent ruffles and lines were drawn through ruffles on the frame when the ruffle was at its brightest fluorescence by eye. Line scans of fluorescent intensity were taken. The Fluorescent peak was defined as the highest value that occurred prior to a large fluorescent loss (lamellipodia leading edge). Fluorescent valleys were defined as a random point taken from the low fluorescent values observed after a fluorescent peak and before fluorescence was observed to rise in the cell cytoplasm (Lamellipodia body). RhoA biosensor enrichment in retracting ruffles was defined as 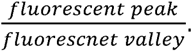

<u>pMLC analysis</u> (Fig. 3B-D) was performed in Fiji. Images were max projected for the stacks where r anti-α-actinin staining was in focus. The resulting projection was used to trace a whole cell ROI with the anti-α-actinin channel. Additionally, anti-α-actinin staining was used to trace a lamellipodia ROI which was defined as the area of anti-α-actinin signal enrichment at the cell periphery that appeared ruffling. Additionally and background ROI was drawn for each cell. Mean grey value and integrated density were measured of the ROIs in the pMLC channel. Total cell and lamellipodia ROIs were normalized to background by directly subtracting mean grey value of the background ROI (for mean grey value) or by subtracting the background mean grey value multiplied by the area of the ROI being normalized from the integrated density of the ROI (for integrated density). Enrichment was defined as 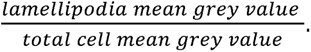. Percent of total cell was defined as 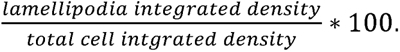

<u>nmMyoIIb and α-actinin stress fiber population analysis</u> (Fig. 3E-F) was performed in Fiji. Images were max projected to include the stacks where both anti-nmMyoIIb and anti-α-actinin staining were both in focus. α-actinin lamellipodia area was defined by drawing an ROI from the leading edge anti-α-actinin signal ruffles to the most proximally visible anti-α-actinin transverse arc. The same process was repeated for nmMyoIIb lamellipodia area. Transverse arcs were defined as linear or curved actin filaments running parallel to the lamellipodia. A new total ROI was created by using the OR function from the Fiji ROI manger on the α-actinin and nmMyoIIb lamellipodia area ROIs. Additionally an overlap ROI was created by using the AND function from the Fiji ROI manager on the α-actinin and nmMyoIIb lamellipodia area ROIs. The area of α-actinin and nmMyoIIb lamellipodia area ROIs that overlapped was normalized to total area of the lamellipodia by calculating the percent of total nmMyoIIb + α-actinin ROIs that overlap which was defined as 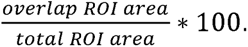The percent of α-actinin ROI in combined nmMyoIIb and α-actinin ROI was defined as 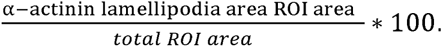

<u>Sucrose gradient analysis</u> (Fig. S4E, 7B) was performed using the analyze gel too in Image J. For fractions with visible signal, area of GFP or ARHGAP29 was calculated. To account for expression differences, total area per condition was calculated and percentage of area per fraction was defined as 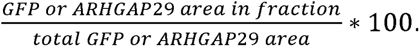

<u>GST-GTPase binding HA-GFP-ARHGAP29 from lysate</u> (Fig. 6B,D) was performed using the analyze gel tool in image J. Area of HA-GFP-ARHGAP29 lysate and area of pulldown conditions was calculated. To account for varied transfection efficiency of ARHGAP29 constructs, binding of GST-GTPase to HA-GFP-ARHGAP29 was defined as 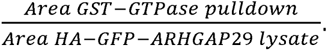 Data across the data set was normalized to a median value.

<u>RhoA binding purified HA-GFP-ARHGAP29</u> (Fig. 6E) was performed using the analyze gel tool in Image J. Area of RhoA and area of HA-GFP-ARHGAP29 was calculated. To account for varied transfection efficiency and Affigel loading, binding of RhoA to HA-GFP-ARHGAP29 was defined as 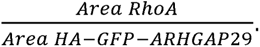

*<u>ARHGAP29 lamellipodia enrichment</u>* (Fig. 7D) was calculated in Image J using images that were max projected on the stacks where GFP-Rap2a and ARHGAP29 lamellipodia localized signal was in focus. Per cell, the GFP channel was used to define the cell perimeter. An ROI was traced on the outside of the GFP channel and defined as the whole cell while another ROI was traced around the lamellipodia localized ARHGAP29 and defined as the lamellipodia ROI. The ROIs were then applied to the ARHGAP29 channel and the mean grey value was measured. ROIs were also used to measure the mean grey value of the background fluorescence. Data was expressed as a ratio of mean grey value which was defined as 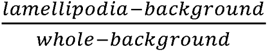 where a value greater than 1 represents an enrichment of ARHGAP29 in the lamellipodia.

*<u>GST-C1-RhoGAP mutants binding GTPases analysis</u>* (Fig. 8E) was performed in Image J using the analyze gels tool. Area of GTPase and GST-C1-RhoGAP were obtained from western blot images. For both WT and arginine finger binding, GTPase binding was calculated as 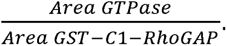 Fold increase in binding was calculated as 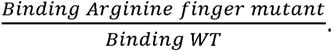 To avoid antibody variation, all three replicates per GTPase were analyzed from the same western blot membrane.

*<u>Intracellular/Whole cell fluorescence</u>* ratio (Fig. 8G) was calculated in Fiji using images that were max projected on the stacks where GFP-Rap2a signal was in focus. Per cell, the actin channel was used to define the cell perimeter. An ROI was traced on the outside of the actin channel and defined as the whole cell while another ROI was traced on the inside of the actin channel and defined as the intracellular ROI. The ROIs were then applied to the GFP-Rap2a channel and the integrated density was measured. ROIs were also used to measure the integrated density of the background fluorescence. Data was expressed as a ratio of integrated density which was defined as 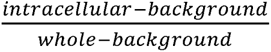 where a value of 1 would indicate all the signal was intracellular.

<u>Rap2 activity pulldown analysis</u> (Fig. 8I) was performed using the analyze gel tool in Image J. Area of Rap2 from the lysate input and from the activity pulldown was calculated. Rap2 from the pulldown was normalized to Rap2 in the lysate. Rap2 activity was then defined as 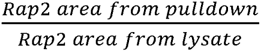 per condition. Data was normalized to the median replicate of the control condition.

**Table 1:**
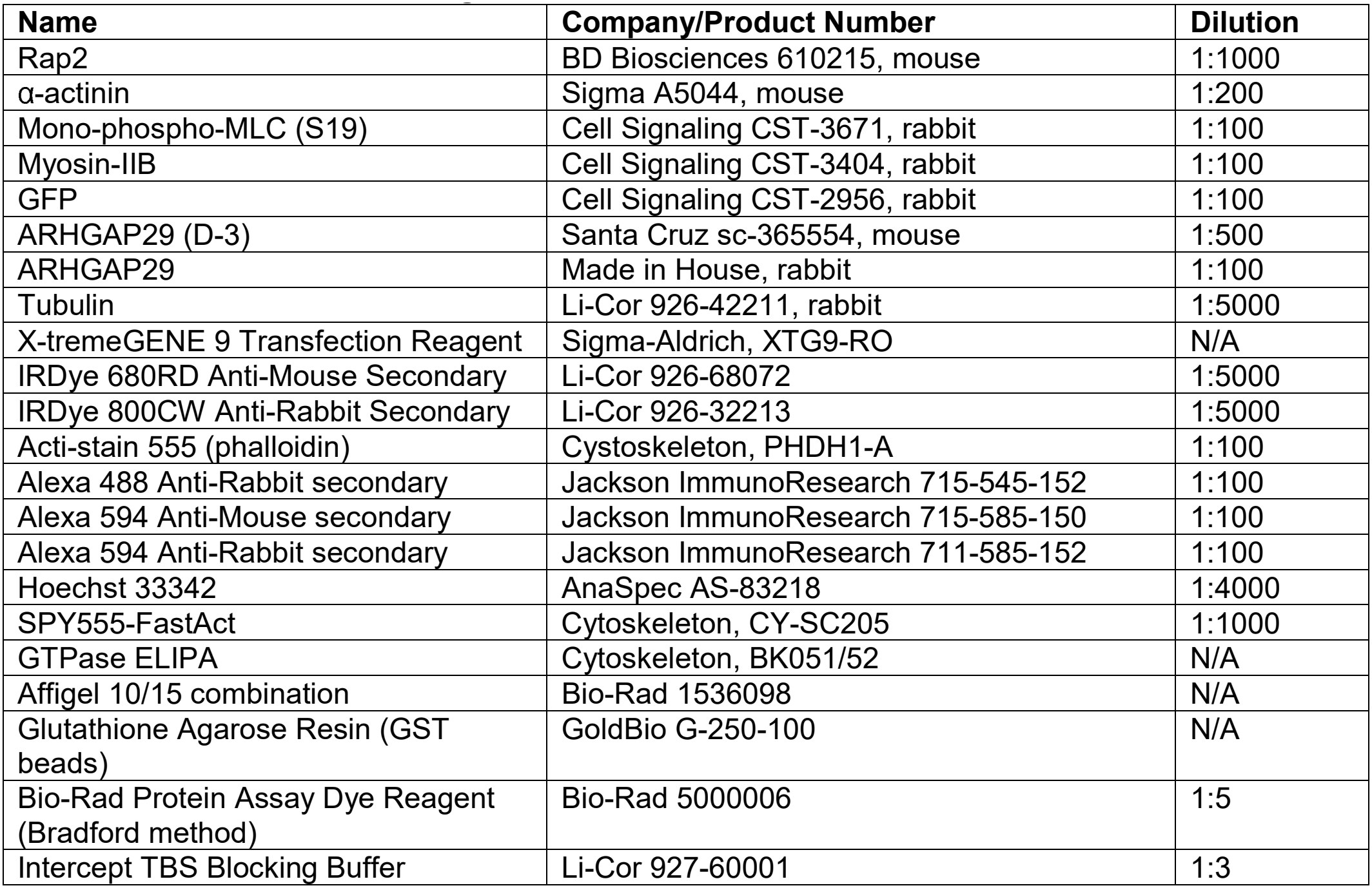
Antibodies and Reagents.

| **Name** | **Company/Product Number** | **Dilution** |
|---|---|---|
| Rap2 | BD Biosciences 610215, mouse | 1:1000 |
| α-actinin | Sigma A5044, mouse | 1:200 |
| Mono-phospho-MLC (S19) | Cell Signaling CST-3671, rabbit | 1:100 |
| Myosin-IIB | Cell Signaling CST-3404, rabbit | 1:100 |
| GFP | Cell Signaling CST-2956, rabbit | 1:100 |
| ARHGAP29 (D-3) | Santa Cruz sc-365554, mouse | 1:500 |
| ARHGAP29 | Made in House, rabbit | 1:100 |
| Tubulin | Li-Cor 926-42211, rabbit | 1:5000 |
| X-tremeGENE 9 Transfection Reagent | Sigma-Aldrich, XTG9-RO | N/A |
| IRDye 680RD Anti-Mouse Secondary | Li-Cor 926-68072 | 1:5000 |
| IRDye 800CW Anti-Rabbit Secondary | Li-Cor 926-32213 | 1:5000 |
| Acti-stain 555 (phalloidin) | Cystoskeleton, PHDH1-A | 1:100 |
| Alexa 488 Anti-Rabbit secondary | Jackson ImmunoResearch 715-545-152 | 1:100 |
| Alexa 594 Anti-Mouse secondary | Jackson ImmunoResearch 715-585-150 | 1:100 |
| Alexa 594 Anti-Rabbit secondary | Jackson ImmunoResearch 711-585-152 | 1:100 |
| Hoechst 33342 | AnaSpec AS-83218 | 1:4000 |
| SPY555-FastAct | Cytoskeleton, CY-SC205 | 1:1000 |
| GTPase ELIPA | Cytoskeleton, BK051/52 | N/A |
| Affigel 10/15 combination | Bio-Rad 1536098 | N/A |
| Glutathione Agarose Resin (GST beads) | GoldBio G-250-100 | N/A |
| Bio-Rad Protein Assay Dye Reagent (Bradford method) | Bio-Rad 5000006 | 1:5 |
| Intercept TBS Blocking Buffer | Li-Cor 927-60001 | 1:3 |

## ACKNOWLEDGEMENTS

This work was funded by the National Institutes of Health grant R35-GM16120 to R.P, and NIH T32 GM136444 and Bolie Scholarship to AN. The authors declare no competing financial interests. Thanks to the Garcia-Matta lab for providing the dTom-2xrGBD RhoA biosensor.

Thank you to Paige Neumann for grammatical editing of this manuscript.

## FIGURE LEGENDS

**Supplementary Figure 1: Validation of ARHGAP29 KO and ARHGAP29 KD cell lines.**

**(A-B)** Validation of ARHGAP29 KO cell lines. Western blot of control and ARHGAP29 KO lines

**(A).** Alignment of WT, and ARHGAP29 KO exon 11 alleles showing indels in the ARHGAP29 KO clones causing frame shift mutations **(B).**

**(C)** Western blot of control (parental) and ARGHAP29 shRNA KD cell lines treated with 72 hours of doxycycline.

**Supplementary Figure 2: RhoA GAP assay data**

**(A-B)** Further data from the ARHGAP29 C1-RhoGAP domain GAP assay on RhoA measuring absorbance at 360nm. Sample replicate showing controls and experimental groups used during the GAP assay **(A).** Linear regression fit to the RhoA + ARGHAP29 C1-RhoGAP domain and RhoA alone conditions from all three replicates **(B).**

**Supplementary Figure 3: PAE plots from Alphafold predictions of ARHGAP29 C1-RhoGAP domain and GTPase interactions**

**(A-B)** PAE plots and IPTM values showing the confidence of interactions across the Alphafold predictions for ARGHAP29 C1-RhoGAP domain binding of RhoA-GTP **(A)** and Rap2a-GTP **(B).**

**Supplementary Figure 4: ARHGAP29 dimerizes at the F-Bar domain**

**(A-C)** Alphafold predictive modeling of two ARHGAP29 proteins forming a dimer, visualized in ChimeraX. PAE plot and IPTM value showing confidence of the interaction between the two ARHGAP29 proteins **(B).** Predicted ARHGAP29 dimer model colored by PAE domains showing confidence in the interaction of ARHGAP29 proteins at the F-Bar domain **(C).**

**(D-E)** Lysates from cells transfected with HA-GFP-ARHGAP29 WT, HA-GFP-ARHGAP29 ΔF-Bar, and HA-GFP-ARHGAP29 with lysate treated with SDS were loaded on a sucrose gradient. Fractions were collected from the gradient and HA-GFP-ARHGAP29 quantity in each fraction was assessed by western blot Quantification of percent of total HA-GFP-ARHGAP29 across sucrose gradient fractions **(E).** Error bars represent SEM.

**Supplementary Figure 5: PAE plots from Alphafold predictions of ARHGAP29 dimer interactions with GTPases.**

**(A-C)** PAE plots and IPTM values showing the confidence of interactions across the Alphafold predictions for ARHGAP29 dimer binding RhoA-GTP **(A)**, Rap2a-GTP **(B)**, and RhoA-GTP and Rap2a-GTP **(C).**

**Supplementary Movie 1: Control cell actin dynamics**

Control cell treated with 72 hours of doxycycline and 2 hours of SPY555-FastAct. Images were taken every 2 minutes for 1 hour. Images are max projections of a z-stack taken across a 5 µm range at 1 µm intervals.

**Supplementary Movie 2: ARHGAP29 KD cell actin dynamics**

ARHGAP29 KD cell treated with 72 hours of doxycycline and 2 hours of SPY555-FastAct. Images were taken every 2 minutes for 1 hour. Images are max projections of a z-stack taken across a 5 µm range at 1 µm intervals.

