## Supplemental Figures for "Regulation of RhoA Dynamics at the Lamellipodia by ARHGAP29/Rap2 Complex During Cell Migration"

### Supplementary Figure 1

**A**

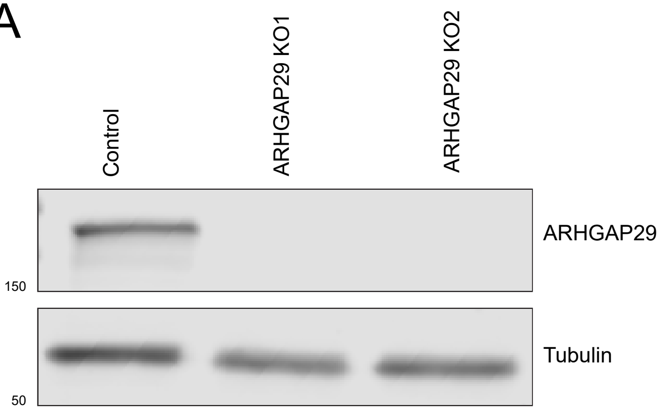


**B**

ARHGAP29 Exon 11

```
WT                      1 CTTGAAGCAGAGAATGCTCTCAAAAAGGCAAAATTATTATGCATGCAACGTCAAGATGAATATGA 65
ARHGAP29 KO2 Allele 1+2 1 CTTGAAGCAGAGAATGCTCTCAAAAAGGCAAAATTATTATGCATGCAACGTCAAGATGAATATGA 65
ARHGAP29 KO1 Allele 1   1 CTTGAAGCAGAGAATGCTCTCAAAAAGGCAAAATTATTATGCATGCAACGTCAAGATGAATATGA 65
ARHGAP29 KO1 Allele 2   1 CTTGAAGCAGAGAATGCTCTCAAAAAGGCAAAATTATTATGCATGCAACGTCAAGATGAATATGA 65

WT                      65 GAAAGCAAAGTCTTCCATGTT-TCGTGCAGAAGAGGAGCATCTGTCTTCAAGTGGCGGATTAGCA 129
ARHGAP29 KO2 Allele 1+2 65 GAAAGCAAAGTCTTCCATGTTTTCGTGCAGAAGAGGAGCATCTGTCTTCAAGTGGCGGATTAGCA 130
ARHGAP29 KO1 Allele 1   65 GAAAGCAAAGTCTTCCATGT--TCGTGCAGAAGAGGAGCATCTGTCTTCAAGTGGCGGATTAGCA 128
ARHGAP29 KO1 Allele 2   65 GAAAGCAAAGTCTTCCATGTCTTCGTGCAGAAGAGGAGCATCTGTCTTCAAGTGGCGGATTAGCA 130

WT                      130 AAAAATCTCAACAAGCAACTAGAAAAAAAGCGAAGGTTGGAAGAGGAGGCTCTCCAAAAA 189
ARHGAP29 KO2 Allele 1+2 131 AAAAATCTCAACAAGCAACTAGAAAAAAAGCGAAGGTTGGAAGAGGAGGCTCTCCAAAAA 190
ARHGAP29 KO1 Allele 1   129 AAAAATCTCAACAAGCAACTAGAAAAAAAGCGAAGGTTGGAAGAGGAGGCTCTCCAAAAA 188
ARHGAP29 KO1 Allele 2   130 AAAAATCTCAACAAGCAACTAGAAAAAAAGCGAAGGTTGGAAGAGGAGGCTCTCCAAAAA 190
```

**C**

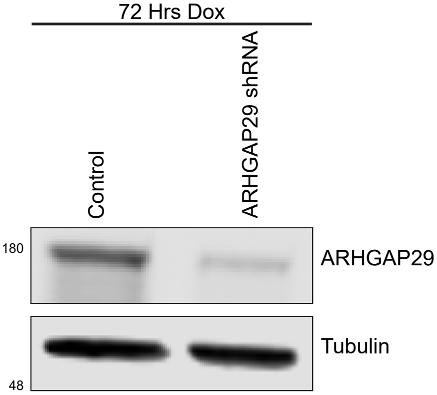

Supplementary Figure 2

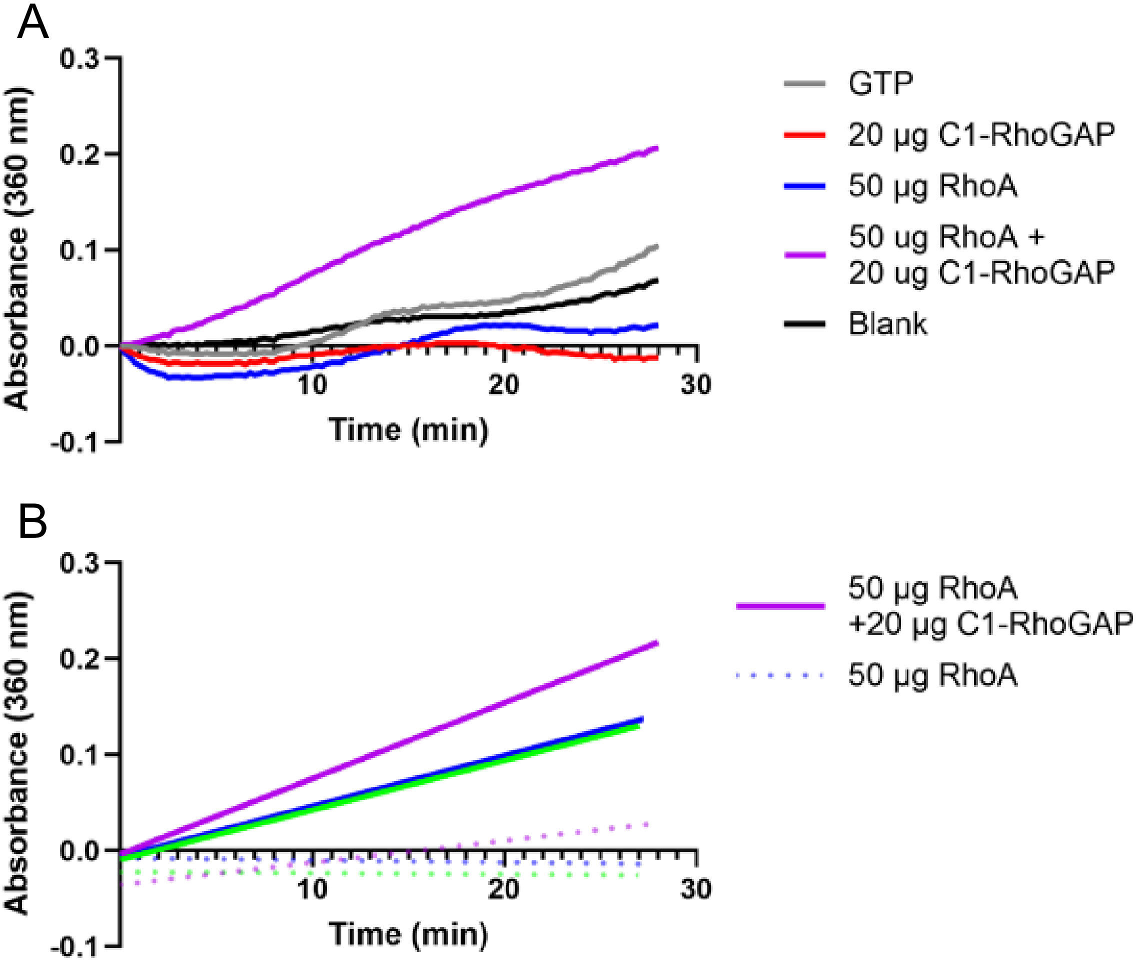

Supplementary Figure 3

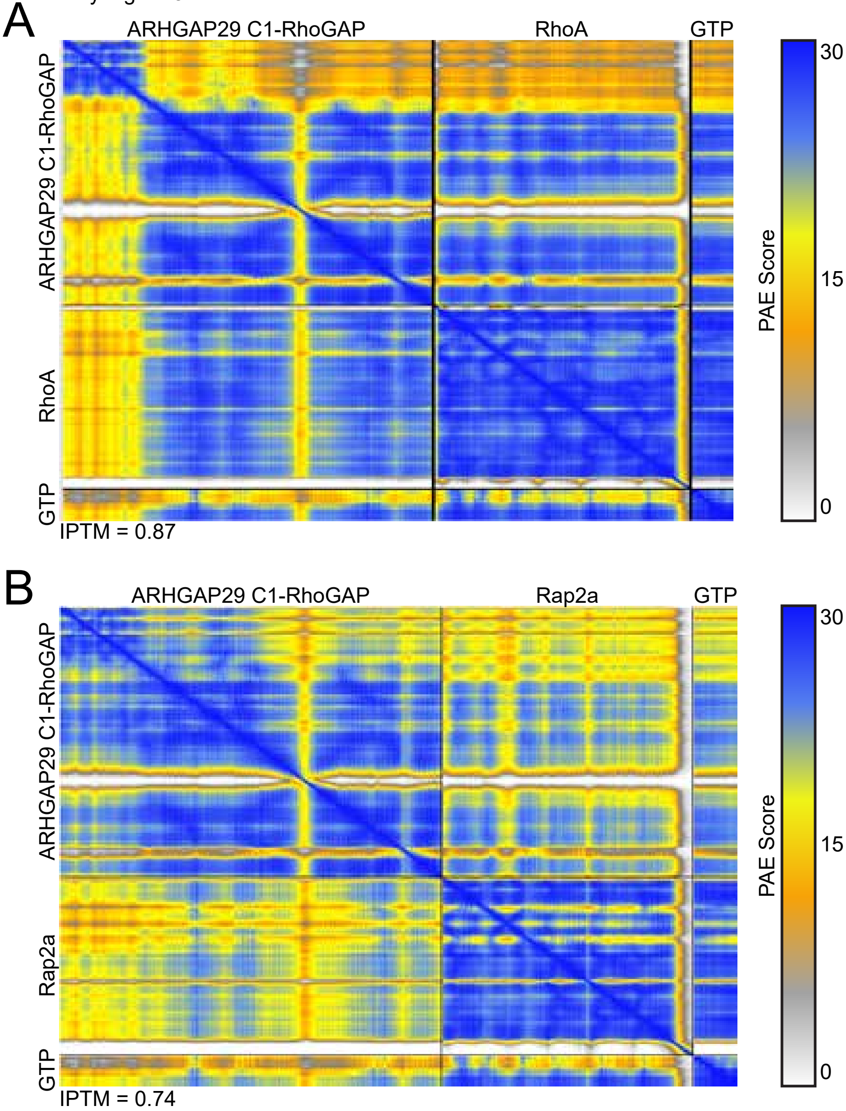

Supplementary Figure 4

**A**

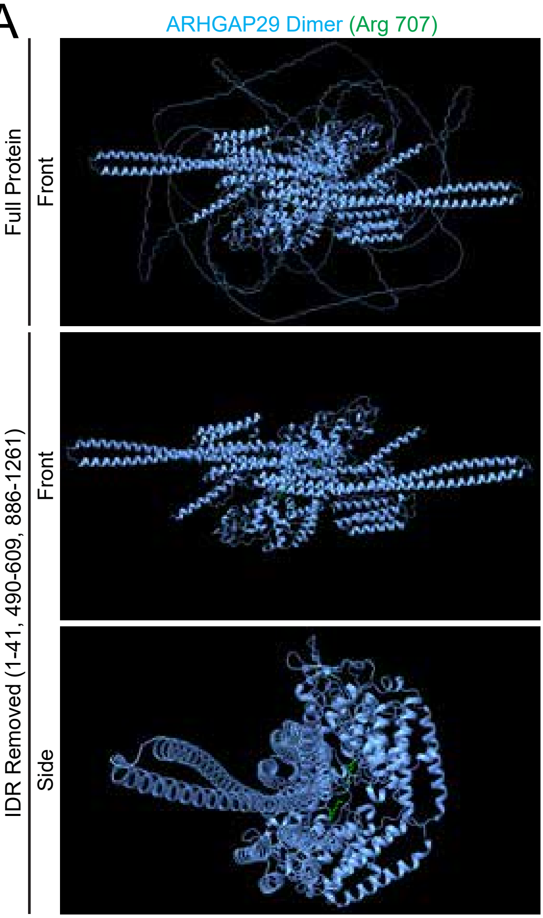


**B**

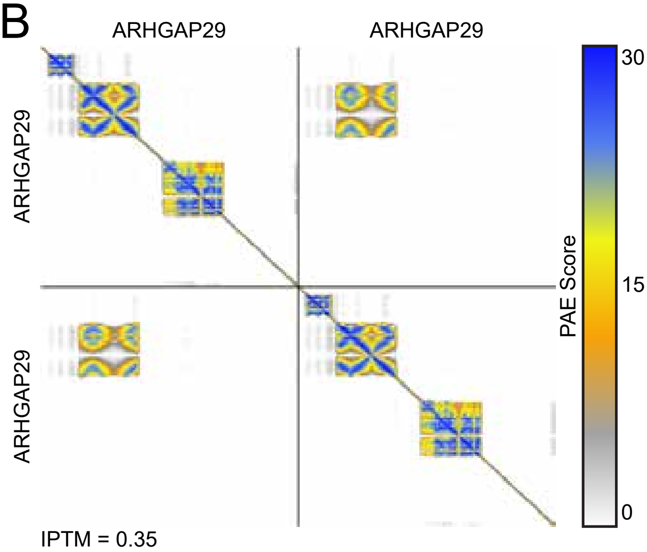


**C**

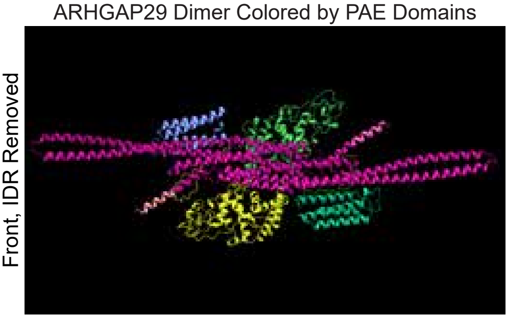


**D**

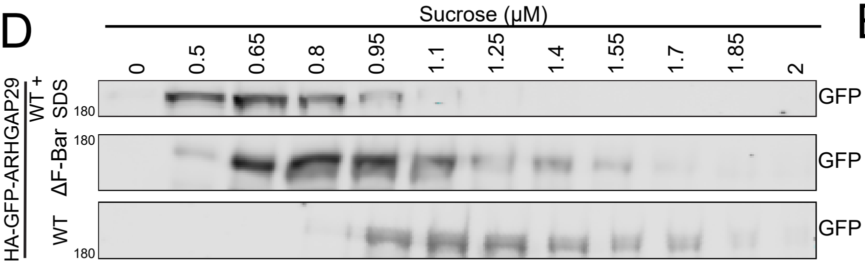


**E**

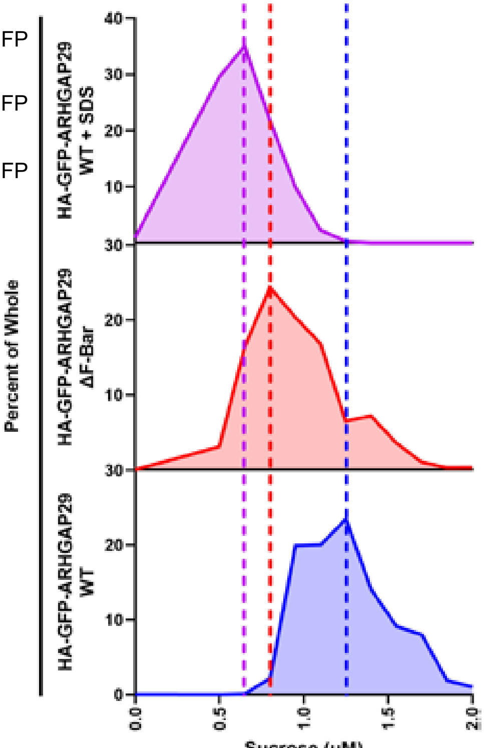

Supplementary Figure 5

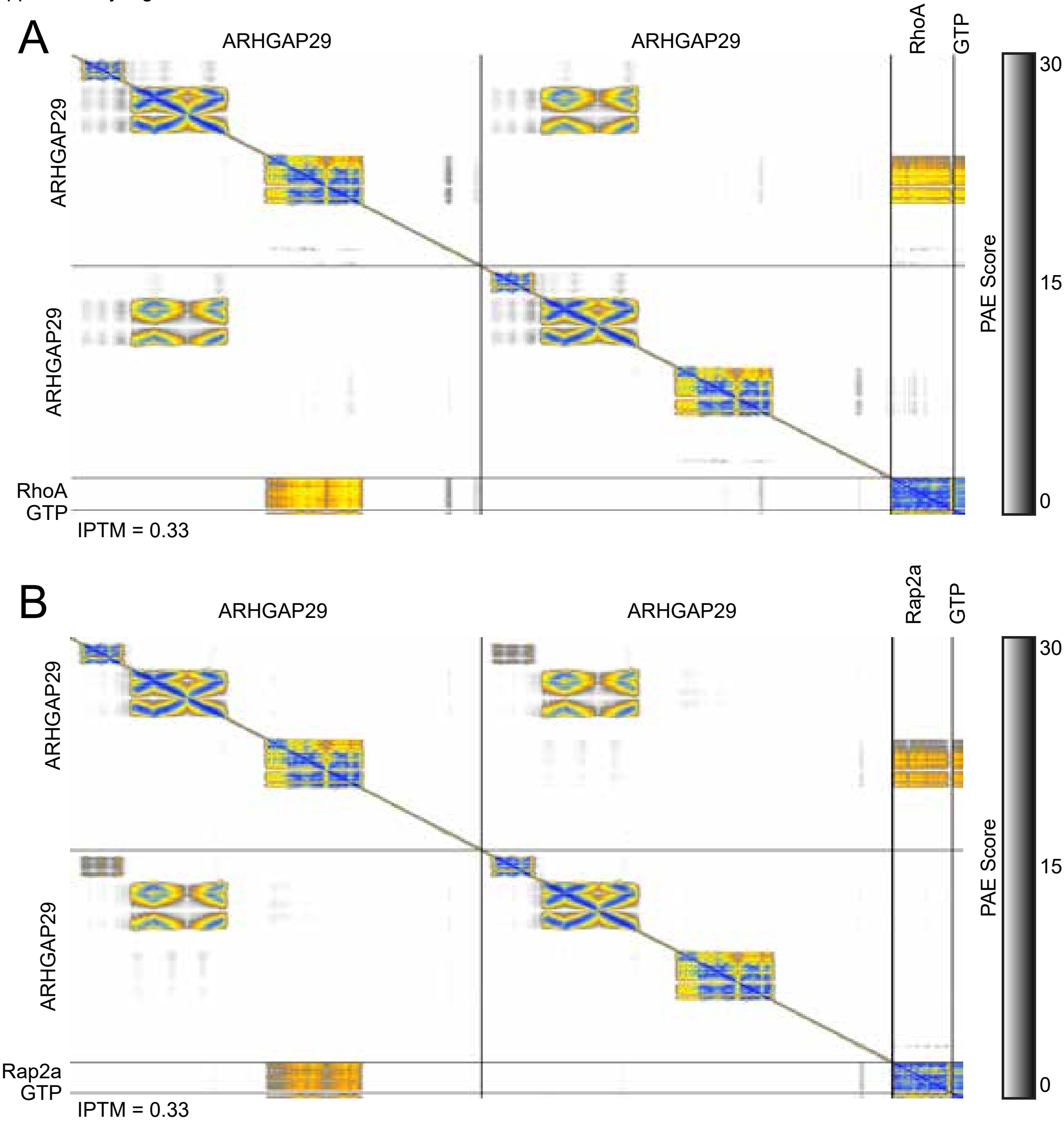
